# KOBE: an integrated toolkit for evolutionary genomics analysis on multi-species A-to-I RNA editomes

**DOI:** 10.64898/2026.12.02.770983

**Authors:** Qiuhua Xie, Ling Ma, Wanzhi Cai, Hu Li, Yuange Duan

## Abstract

A-to-I RNA editing contributes to molecular diversity through condition-dependent regulation, while the evolutionary conservation of editing sites maintains the genetic basis for such adaptive plasticity. Both “variability” and “conservation” are indispensable pillars of the RNA editing mechanism. However, existing bioinformatics tools primarily focus on identification or differential editing analysis within single species, emphasizing editing variability, while leaving cross-species evolutionary comparisons insufficiently supported. Here, we developed KOBE-81 (<u>K</u>it for <u>O</u>rthology-<u>B</u>ased <u>E</u>diting analysis – <u>8</u> modules in <u>1</u>), abbreviated as KOBE, an integrated toolkit that combines conventional RNA editing analyses with orthology-based mapping, conservation assessment/visualization, and recovery of editing sites. Using representative mammals and insects as examples, KOBE identified 104 conserved editing sites between humans and mice and 37 conserved sites among four distantly related insect species, including recoding events in essential genes *GRIA2*, *ZNF397*, *CDK13*, *qvr*, and *Cadps*. Moreover, orthology-guided screening recovered numerous editing signals missed by stringent *de novo* identification, including experimentally validated editing in gene *lethal(1)G0196*. KOBE also integrates traditional modules like editing identification, annotation, and differential analysis. Together, by bridging the two complementary facets, conservation and variation, of RNA editing, KOBE provides a highly accessible toolkit for comprehensive exploration of the evolutionary dynamics of RNA editing (https://github.com/mao1qaz/KOBE).

**Graphic Abstract:** 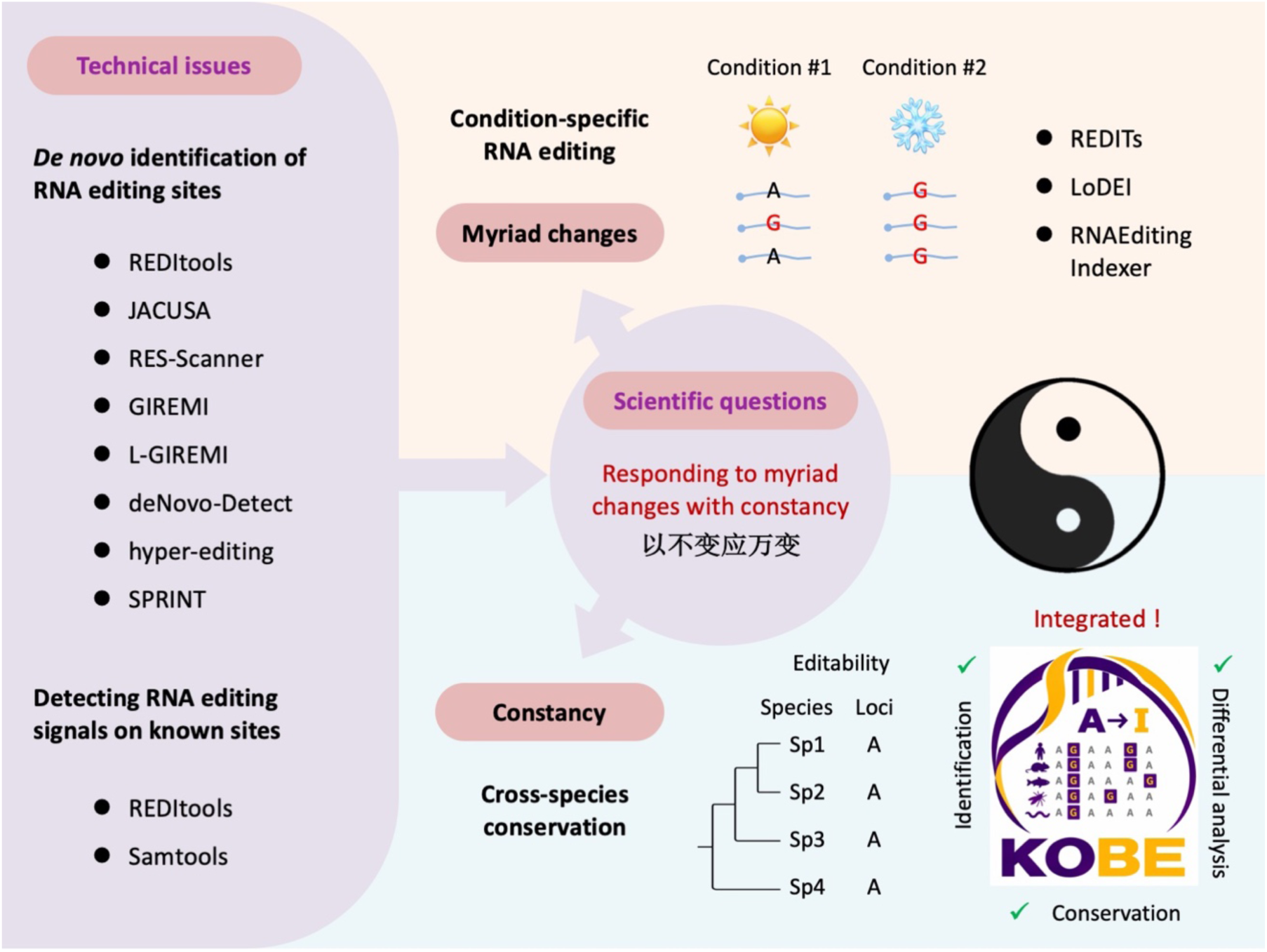

KOBE (https://github.com/mao1qaz/KOBE) integrates conventional RNA editing analyses with additional cross-species orthology mapping to investigate evolutionarily conserved/species-specific editing sites and recover sites missed by *de novo* RNA editing identification, advancing our understanding of both the variability and conservation of RNA editing.

**Key points:**

- KOBE integrates RNA editing identification, differential analysis, and evolutionary comparisons.
- It enables orthology-based mapping and visualization of conserved RNA editing across species.
- It recovers editing sites missed by *de novo* identification through orthology-guided screening.

## Introduction

Understanding the origins and evolutionary mechanisms of biodiversity is one of the central goals in life sciences. Although DNA-level variation contributes to biological diversity, its all-or-none nature may lead to pleiotropic effects and thus be subject to purifying selection (1). In contrast, adenosine-to-inosine (A-to-I) RNA editing, one of the most prevalent forms of RNA modification in cellular organisms (2,3), introduces A-to-G changes at the post-transcriptional level, allowing molecular diversity to be flexibly regulated across temporal and spatial contexts (4). Previous studies have identified highly conserved RNA editing events across divergent evolutionary lineages (5–7), providing high-priority candidates for investigating the adaptive significance of RNA editing (8).

Based on the evolutionary conservation of editing sites, it has been proposed that the evolutionary advantage of particular adaptive RNA editing events lies in “responding to myriad changes with constancy” (derived from an old Chinese saying, **Graphic Abstract**) (9). Here, constancy refers to the deep evolutionary conservation of the genomic adenosine at an editing site across multiple species, whereas myriad changes refers to the flexible regulation of RNA editing levels across different cells, tissues, developmental stages, physiological states, and environmental conditions. In fact, cross-species conservation (constancy) and condition-specific variation (changes) represent two fundamental scientific questions in RNA editing research. The former primarily concerns fundamental evolutionary questions regarding adaptation (10,11), whereas the latter focuses on differential RNA editing between biological conditions, encompassing, but not limited to, studies of human diseases under physiological *versus* pathological conditions (12,13).

Retrospectively, scientific discoveries and technological advances have been closely intertwined and have mutually promoted each other. Appropriate bioinformatics tools can substantially facilitate RNA editing research. Existing computational tools for RNA editing analysis can be broadly classified into two categories (**Graphic Abstract**). The first addresses technical challenges, including the *de novo* identification of RNA editing sites and the detection of editing signals at known sites. Representative tools include REDItools (14), JACUSA (15), RES-Scanner (16), GIREMI (17), L-GIREMI (18), deNovo-Detect (19), hyper-editing (20), SPRINT (21). The second category addresses biological questions related to condition-specific RNA editing, primarily through the identification of differentially edited sites between samples or the calculation and comparison of metrics such as RNA editing indices. Representative tools include REDITs (22), LoDEI (23), RNAEditingIndexer (24). However, virtually all these tools operate within a single-species framework and, in terms of the biological questions they address, predominantly focus on only one of the two fundamental pillars of RNA editing: the condition-specific variation (changes). In contrast, dedicated tools for the analysis of cross-species conservation of RNA editing (constancy) remain largely unavailable.

Focusing exclusively on RNA editing variation within single species overlooks an important fact: the evolutionary basis of this variability ultimately lies in the long-term maintenance of genomic adenosines at editable positions. The longer an editing site has been evolutionarily maintained, as reflected by the broader phylogenetic divergence among species sharing the conserved site, the greater its potential biological significance may be (5,7). Therefore, computational tools specifically designed to analyze the cross-species conservation of RNA editing are urgently needed.

Here, we developed KOBE-81 (<u>K</u>it for <u>O</u>rthology-<u>B</u>ased <u>E</u>diting analysis – <u>8</u> modules in <u>1</u>), hereafter abbreviated as KOBE, an integrated toolkit that incorporates established workflows for RNA editing site identification and differential editing analysis while introducing dedicated modules for orthology-based mapping of RNA editing sites across multiple species, assessment and visualization of conserved editing events, and recovery of editing sites based on orthology (**Figure 1**). Using test datasets from multiple species, KOBE successfully identified known functionally important conserved editing sites, including the mammalian *GRIA2* Q>R site and many recoding sites in the insect *qvr* and *Cadps* genes. We particularly highlight the orthology-based modules, which not only identify conserved RNA editing sites but also recover editing events missed by stringent *de novo* identification pipelines. Representative editing sites recovered by these modules were further validated by Sanger sequencing.

**Figure 1.**
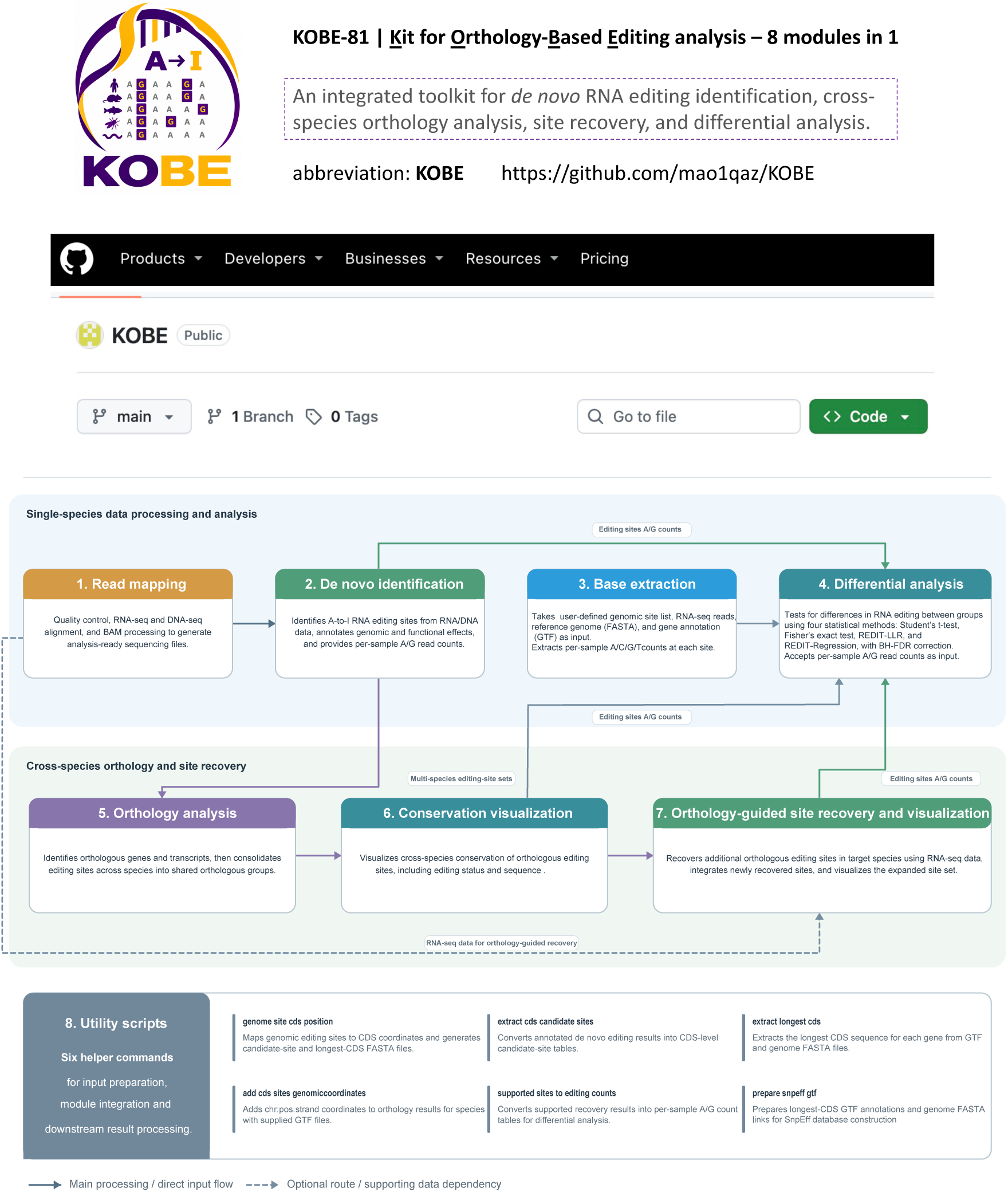
Overview of the KOBE toolkit and its eight functional modules. KOBE integrates single-species RNA editing analyses (Modules 1-4), cross-species orthology mapping, conservation visualization, and orthology-guided editing-site recovery (Modules 5-7), together with auxiliary utility scripts (Module 8). Arrows indicate the main workflow and data dependencies among modules, enabling integrated analysis of condition-specific editing variation and evolutionary conservation.

Overall, KOBE addresses a major gap in computational tools for cross-species RNA editing analysis while retaining essential functionalities for editing-site identification and differential editing analysis. By providing a highly integrated, comprehensive, and user-friendly toolkit for RNA editing researchers, KOBE aims to facilitate comparative evolutionary analyses and promote a deeper conceptual understanding of the biological and evolutionary significance of RNA editing. KOBE is available on github (https://github.com/mao1qaz/KOBE).

## Results

### Module 1: mapping RNA and DNA sequencing data

KOBE integrates traditional RNA editing analyses (Modules 1-4), specialized conservation analysis (Modules 5-7, main novelty), together with auxiliary utility scripts (Module 8). Module 1 handles the basic mapping processes. Users provide a reference genome (FASTA), a gene annotation file (GTF), raw RNA-seq and DNA-seq reads (FASTQ), and a sample information table (TSV) (**Table 1** for an example of samples used in the next section). KOBE then performs read mapping using two widely adopted aligners, STAR and BWA, to generate alignment files in BAM format.

**Table 1.**
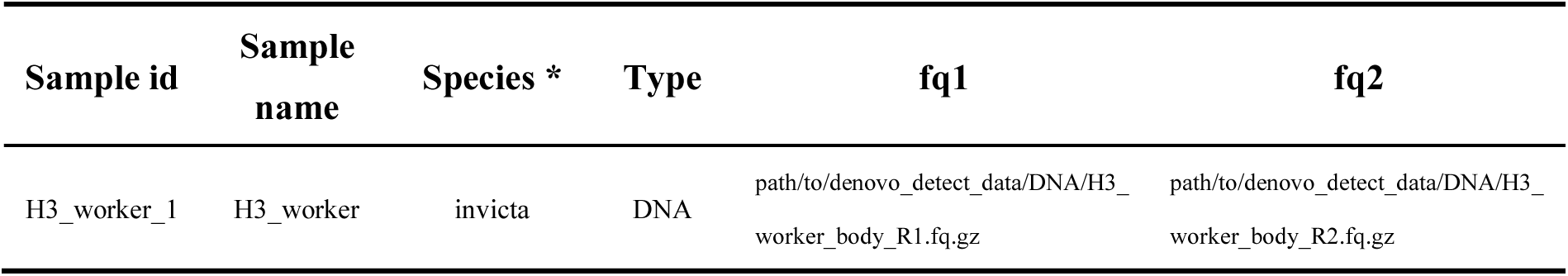
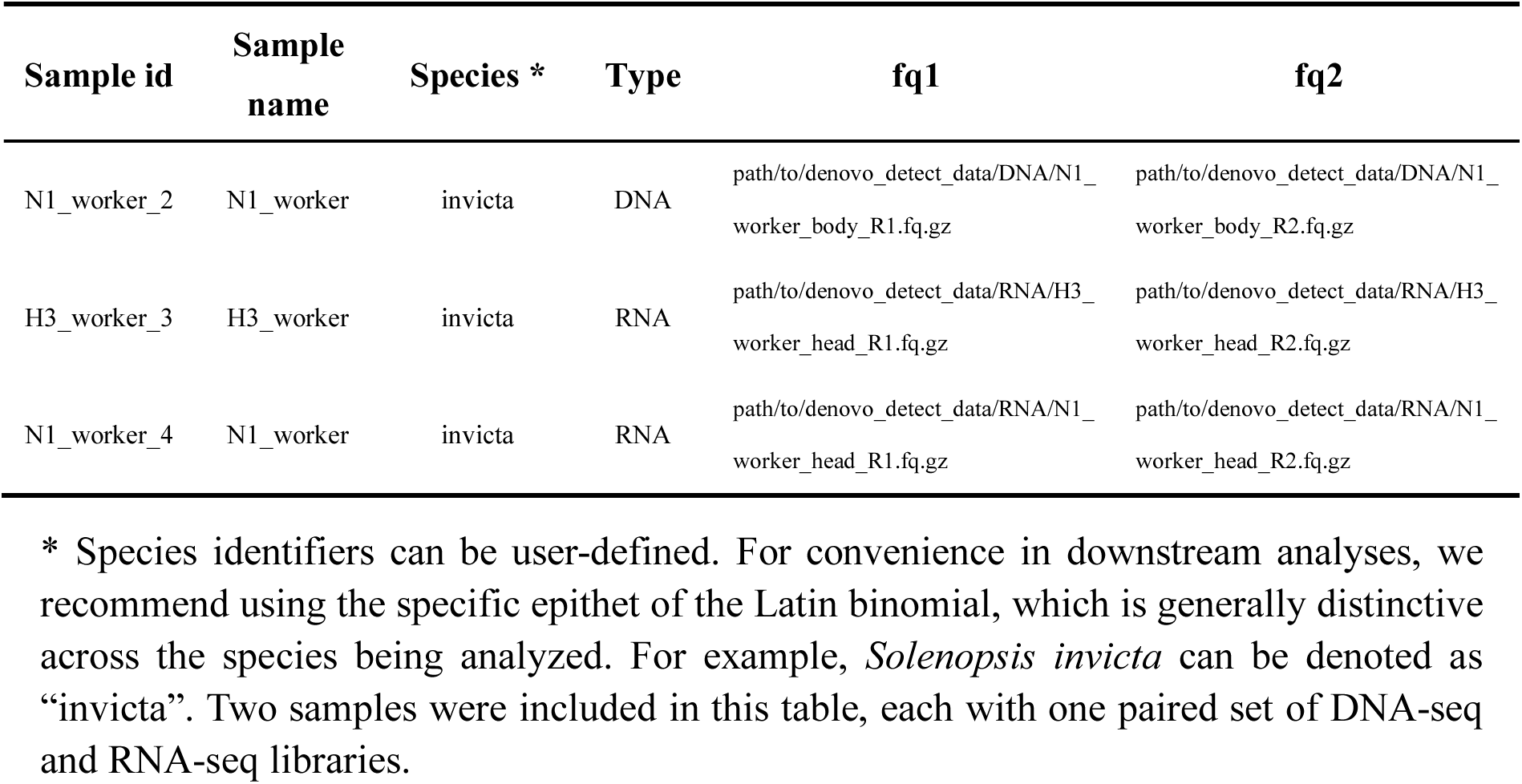
Input file specifications for Module 1.

Conventional RNA editing detection tools typically operate on pre-aligned BAM files and focus primarily on downstream pileup-based variant calling, without explicitly considering how the alignments were generated. In contrast, KOBE emphasizes the importance of accurate read mapping and retains only RNA-seq alignments supported by both STAR and BWA to improve alignment reliability (**Figure 2A**). This strategy is motivated by the fact that read misalignment is a major source of false-positive mismatches in RNA-seq data and can have a greater impact on RNA editing identification than sequencing errors themselves (25). For DNA-seq data, where splice junctions do not complicate read alignment, KOBE uses BWA alone. As read mapping is a well-established procedure in bioinformatics, further implementation details are not elaborated here.

**Figure 2.**
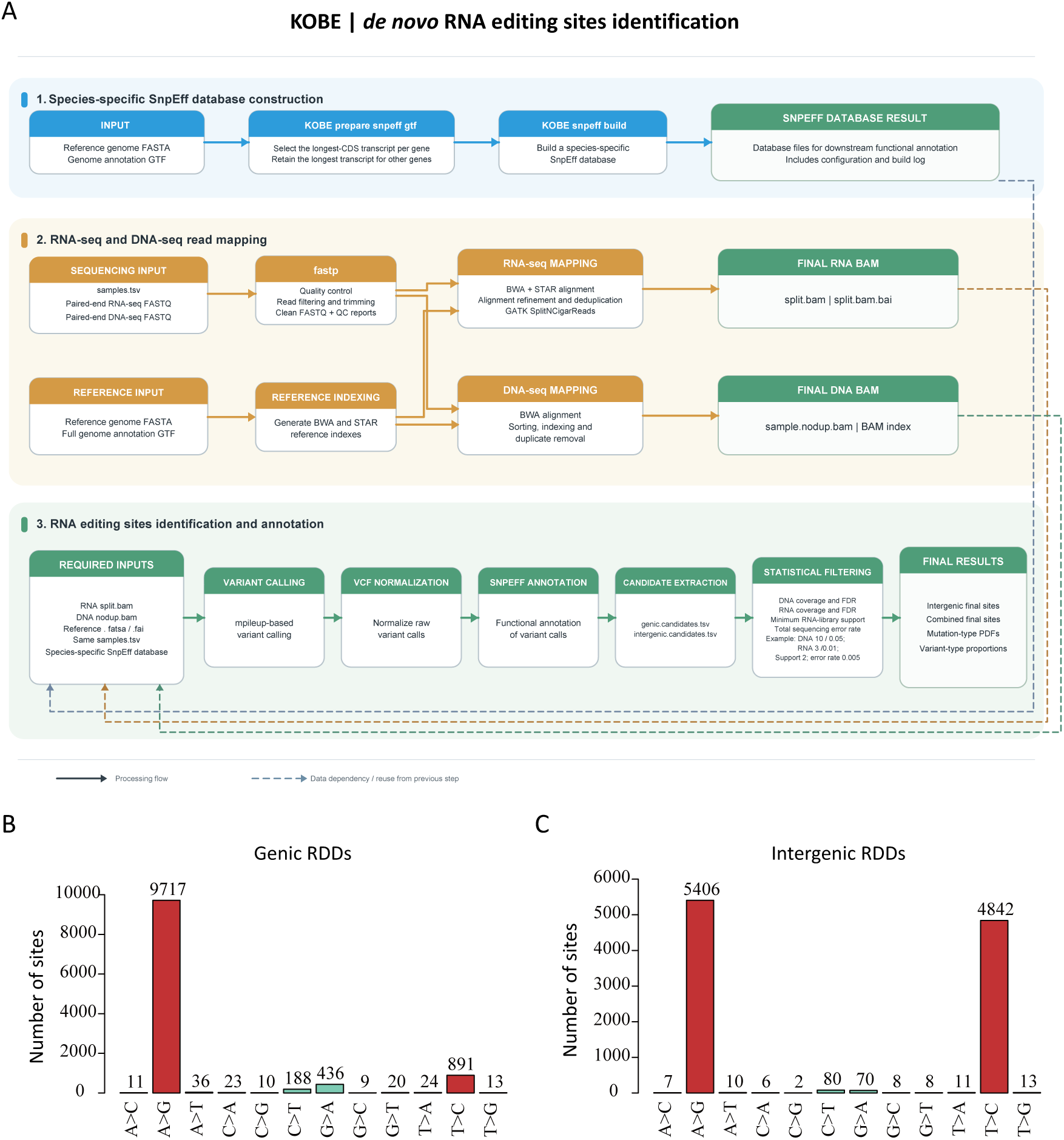
Workflow and performance of KOBE for RNA editing site identification and annotation. (A) Schematic workflow for *de novo* identification and annotation of RNA-DNA differences (RDDs) using matched RNA-seq and DNA-seq data from the same individuals. (B) Distribution of substitution types among RDDs identified in genic regions of the red imported fire ant (*Solenopsis invicta*), with A-to-G substitutions accounting for 75.5% of all RDDs. (C) Distribution of substitution types among intergenic RDDs of *S. invicta*, with A-to-G and T-to-C substitutions collectively accounting for 97.9% of all RDDs.

### Module 2: *de novo* identification of RNA editing sites

Following read mapping, Module 2 identifies candidate variant sites through pileup analysis and quantify the numbers of reads supporting the reference and alternative alleles at each position (**Figure 2A**). RNA-DNA differences (RDDs) are identified by comparing read counts between RNA-seq and DNA-seq. KOBE incorporates binomial tests to assess whether the observed variations in RNA-seq or DNA-seq could arise from sequencing errors. A genuine RDD candidate should exhibit reliable variation in RNA-seq data while showing sufficient DNA-seq coverage (e.g., ≥ 10 reads) without evidence of genomic variation (25). Because occasional alternative reads may occur even at sites with extremely high DNA-seq coverage, DNA variants are considered absent when the binomial test yields a Benjamini-Hochberg-adjusted false discovery rate (FDR) > 0.05.

Specifically, when multiple matched RNA-seq and DNA-seq libraries are provided (e.g., one DNA-seq library of an individual/sample can correspond to multiple tissue-specific RNA-seq libraries; or in other cases, multiple DNA-RNA pairs might be provided), KOBE first evaluates the genomic background using all DNA-seq libraries from each sample. A sample passes DNA-based validation only if all its DNA-seq libraries meet the minimum coverage requirement (≥ 10 reads) and show no significant evidence of genomic variation (FDR > 0.05). For samples passing this validation, the corresponding RNA-seq libraries are individually examined for editing evidence. An RNA-seq library is considered to support an RDD candidate when its coverage exceeds three reads and the binomial test indicates significant RNA variation (FDR < 0.01). Finally, KOBE counts the number of RNA-seq libraries that satisfy both the DNA background validation and RNA variation criteria, retaining only sites supported by at least a user-defined number of libraries (default: two). This strategy is designed to improve the reliability of RDD identification. All parameters can be customized in the configuration file.

Considering that certain transposable elements can be independently transcribed from intergenic regions, as demonstrated for RNA polymerase III-transcribed Alu elements (26), and that some short interspersed nuclear elements (SINEs) can generate polyadenylated transcripts detectable by RNA-seq (27), KOBE identifies editing signals from both genic and intergenic regions. For genic regions, A-to-G substitutions are identified according to the annotated transcriptional orientation. For intergenic regions, where transcriptional orientation is generally unknown, both A-to-G and T-to-C substitutions are considered as potential A-to-I editing signals. If one feels that genic editing sites are more reliable than intergenic ones, then the user can make his/her own choice. The final output is a site-level TSV file, with one row per retained RDD, containing genomic coordinates, substitution-type annotations, and reference and alternative read counts for each sample.

To evaluate Module 2, we analyzed datasets from the red imported fire ant, *Solenopsis invicta*, with two samples each having a matched pair of DNA-seq and RNA-seq data (**Table 1**). We required significant RNA variation (binomial FDR < 0.01) and no significant DNA variation (binomial FDR > 0.05), with supporting evidence from both samples. In genic regions, KOBE identified 9,717 A-to-G sites, accounting for 85.4% of all detected RDDs (**Figure 2B** and **Supplementary Table S1**). In intergenic regions, 5,406 A-to-G and 4,842 T-to-C sites were identified, collectively representing 97.9% of all RDDs (**Figure 2C** and **Supplementary Table S1**). These results demonstrate a strong enrichment of substitutions consistent with A-to-I RNA editing, highlighting the effectiveness of the pipeline in non-model organisms.

### The A-to-G fraction in genic region is likely an underestimation

When interpreting the substitution spectrum, it is important to consider the strand orientation used for variant annotation. SnpEff annotates variants according to the orientation of known transcripts (in GTF files), such that the same genomic substitution may be represented as complementary substitution types depending on the transcriptional strand. For example, some genic T-to-C sites may originate from unannotated antisense transcripts in bidirectionally transcribed regions and thus correspond to A-to-G changes relative to their actual transcriptional orientation. Then, the real A-to-I RNA editing signal might be even higher.

Similarly, if C-to-T changes represent genuine cytidine deamination events, which seem lowly abundant in animals (28), then G-to-A signals may arise from corresponding C-to-T events on the opposite strand. Notably, the eight substitution types other than A-to-G, G-to-A, C-to-T, and T-to-C collectively accounted for only ∼ 1% of RDDs in genic and intergenic regions, respectively. The low proportions of these alternative substitution types are consistent with limited contributions from nonspecific mismatches and support the overall specificity of the RDD identification procedure.

It should be noted that read mapping, *de novo* RDD identification, and functional annotation are not the primary innovations of KOBE. Rather, these modules provide an integrated and convenient preprocessing workflow for downstream evolutionary analyses. Users who already have established pipelines for *de novo* RNA editing site identification and annotation may bypass these initial modules and directly use the subsequent modules dedicated to cross-species comparative analyses. Moreover, as we have explained, it seems unnecessary to compare the performance (e.g., A>G%) of KOBE with other editing identification tools, because most of them rely on pre-aligned BAM file, but the strongest factor affecting editing confidence is actually the reads mapping step which has been optimized in KOBE.

### Module 3: detecting RNA editing signals at known editing sites

Module 3 provides functionality similar to that of REDItools (14), allowing users to examine RNA editing signals at a predefined list of known editing sites in newly generated RNA-seq datasets. As this functionality is already available in existing tools, we do not elaborate extensively on its implementation but instead incorporate it into KOBE as an integral component.

Users provide raw RNA-seq reads (FASTQ), a reference genome (FASTA), a gene annotation file (GTF), a sample information table, and a list of known A-to-I RNA editing sites (**Table 2**).

**Table 2.** Input file specifications for Module 3.

| **Sample id** | **Species** | **fq1** | **fq2** | **Genome fasta** |
|---|---|---|---|---|
| H3_worker_3 | invicta | path/to/base_extract_data/H3_worker_head_R1.fq.gz | path/to/base_extract_data/H3_worker_head_R2.fq.gz | path/to/denovo_detect_data/ref/invicta.fa |
| N1_worker_4 | invicta | path/to/base_extract_data/N1_worker_head_R1.fq.gz | path/to/base_extract_data/N1_worker_head_R2.fq.gz | path/to/denovo_detect_data/ref/invicta.fa |

The first two columns of the editing-site list must specify the genomic coordinates (chromosome and position), while an optional third column indicates the strand orientation. If strand information is absent, all sites are processed according to the positive strand of the reference genome. The output preserves the original input information, with an additional annotation indicating positive-strand extraction when strand information was not provided, followed by the read counts supporting each of the four nucleotides (A, C, G, and T) at every site in each sample. Sites without sequencing coverage are retained, with all nucleotide counts set to zero (**Table 3**).

**Table 3.** Example output format of nucleotide read counts extracted by Module 3.

| **Chromosome** | **Position** | **Strand** | **H3_worker_3_A_count** | **H3_worker_3_C_count** | **H3_worker_3_G_count** | **H3_worker_3_T_count** | **N1_worker_4_A_count** | **N1_worker_4_C_count** | **N1_worker_4_G_count** | **N1_worker_4_T_count** |
|---|---|---|---|---|---|---|---|---|---|---|
| NC_052664.1 | 503815 | unknown_forward_reference | 0 | 0 | 6 | 3 | 0 | 0 | 185 | 1 |
| NC_052664.1 | 1683835 | unknown_forward_reference | 1 | 0 | 3 | 0 | 2 | 0 | 5 | 0 |

This Module is developed for the convenience of users when using this integrated toolkit. Although this Module offers limited methodological novelty when applied to a single species, its integration with the downstream orthology-based mapping modules provides an important advantage. Specifically, editing sites identified in one species can be mapped to homologous positions in other species, where Module 3 can subsequently examine the corresponding RNA-seq data for editing signals. This strategy enables the recovery of potential RNA editing events that may have been missed by conventional (or over-stringent) *de novo* identification pipelines, thereby facilitating more comprehensive cross-species comparisons of RNA editing conservation.

### Module 4: differential RNA editing analysis

While the preceding modules primarily address technical challenges in RNA editing detection, Module 4 shifts the focus toward biological questions. Differential RNA editing analysis is a major area of interest in RNA editing research, as one of the key advantages of RNA editing over DNA mutations is its ability to flexibly regulate editing levels across different biological conditions (29,30). This dynamic nature highlights the importance of comparing editing levels at the same site across different samples or conditions.

In this module, KOBE incorporates the established REDITs software (22) to perform differential RNA editing analysis using four statistical methods: Student’s t-test, Fisher’s exact test, REDIT-LLR, and REDIT-Regression. Users provide reference and alternative allele read counts for each editing site across samples, a minimum read-depth threshold for defining valid samples, sample group assignments, and specified pairwise group comparisons. For each editing site and group comparison, KOBE generates a TSV output containing the number of valid samples, group-wise editing levels and their differences, *P*-values, false discovery rates (FDRs), and significance calls for each statistical method. Additional information, including regression model parameters and test status, is also retained.

KOBE further generates PDF visualizations of the differential editing results (**Supplementary Figures S1** and **S2**; **Supplementary Table S2**). Scatter plots display the pooled or mean editing levels (across replicates) of individual sites in the two groups, with significantly differentially edited sites highlighted. Results from the four statistical methods are presented separately to facilitate comparison.

### Module 5: orthology-based projection of multi-species editing sites

As mentioned in above sections, the evolutionary significance of RNA editing may lie in its ability to respond to myriad changes with constancy (9). While the differential editing analysis described above addresses condition-specific variation (changes), it does not capture the complementary dimension of evolutionary conservation (constancy). Importantly, a prerequisite for the flexible regulation of RNA editing is the long-term evolutionary maintenance of genomic adenosines at editable positions, which preserves the potential for editing-dependent plasticity, namely editability. Accordingly, Module 5 of KOBE is specifically designed to investigate conserved and species-specific RNA editing sites across multiple species (**Figure 3A**). Because noncoding regions generally evolve rapidly and their orthologous relationships are often difficult to establish, this module focuses exclusively on editing sites within coding sequences (CDSs).

**Figure 3.**
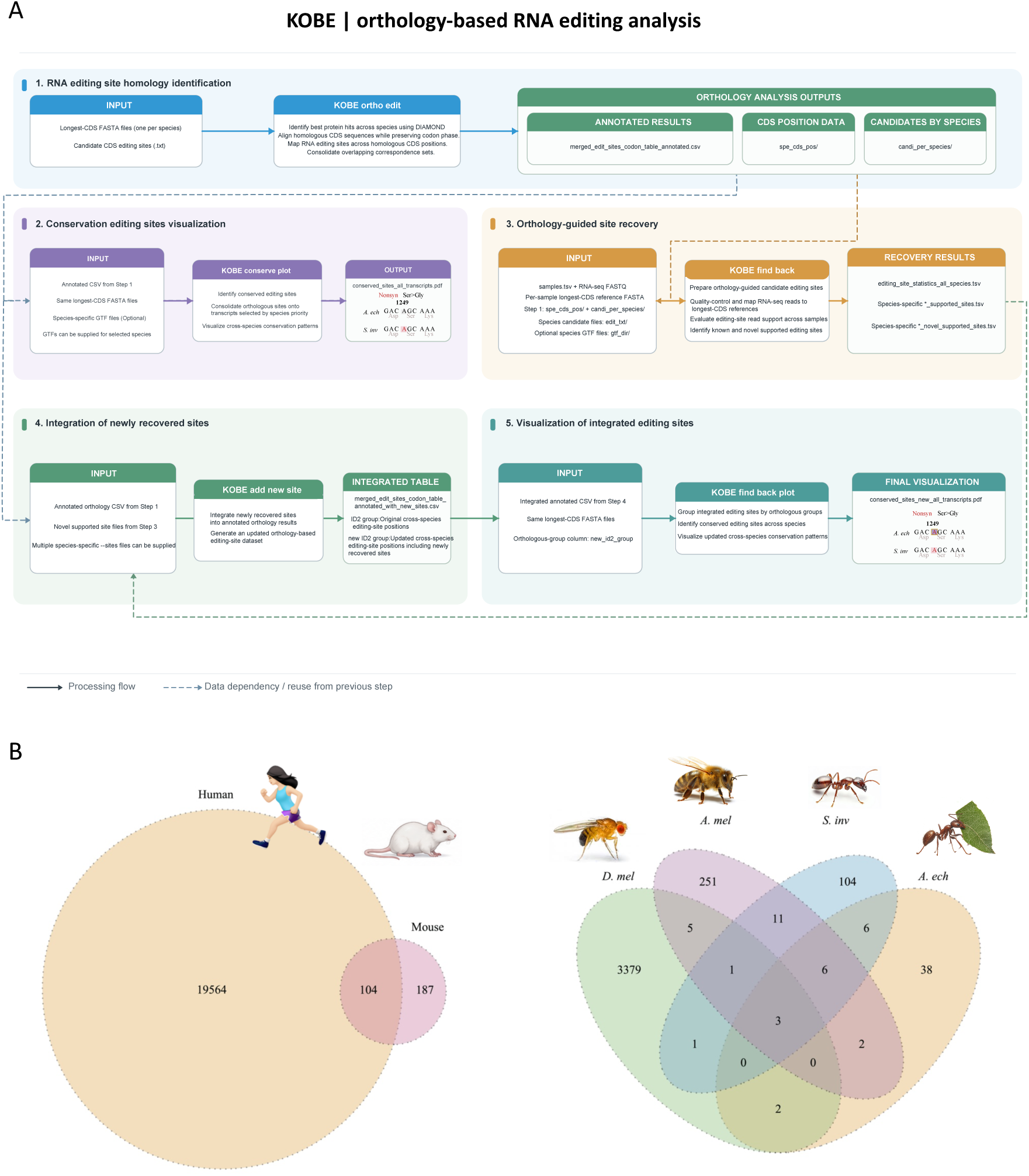
Schematic overview and benchmarking results of the orthology-based modules in KOBE. (A) Workflow of the modules for cross-species orthology-based mapping and analysis of RNA editing sites. (B) Venn diagrams showing conserved RNA editing sites between humans and mice and among four insect species.

Users provide a reference genome (FASTA), a genome annotation file (GTF), and a list of RNA editing sites for each species, with the first two columns specifying genomic coordinates (chromosome and position). If strand information is absent, the transcriptional orientation of the protein-coding gene (PCG) containing the site is automatically assigned according to the GTF file. Using our customized script genome_site_cds_position.py, KOBE automatically selects the transcript with the longest CDS for each PCG from the GTF annotation and converts genomic coordinates into CDS coordinates. The script also generates a FASTA file containing the longest CDS sequences (cds.fa), which can be used as input for orthology-based alignment. In addition, we provide two auxiliary scripts, extract_longest_cds.py and extract_cds_candidate_sites.py, to directly generate the required inputs for the orthology-based alignment module from the results of the *de novo* identification workflow. Alternatively, if the users have their own selected transcript for each gene, then they can directly provide CDS-based editing-site information in a six-column format (transcript, cds_pos, anno, AA_pos, AA_change, and gene_id), together with canonical CDS sequences representing the longest CDS transcript of each PCG.

We first evaluated this module using human and mouse RNA editing datasets. By focusing on coding region, we obtained 19,668 human editing sites (hg38) and 290 mouse editing sites (mm10) from the REDIportal v3 database. Through orthology-based sequence alignment (see **Materials and Methods**), KOBE identified 104 conserved CDS editing sites between the two species (**Figure 3B** and **Supplementary Table S3**), comprising 80 recoding sites, 20 synonymous sites, and four sites classified as mixed (MIX). We define that the sites showing different editing consequences among species, regardless of whether these involve synonymous or nonsynonymous changes, are classified as MIX. These conserved events included the well-characterized Q>R recoding site in the *GRIA2* gene (**Figure 4A** and **Supplementary Table S4**).

**Figure 4.**
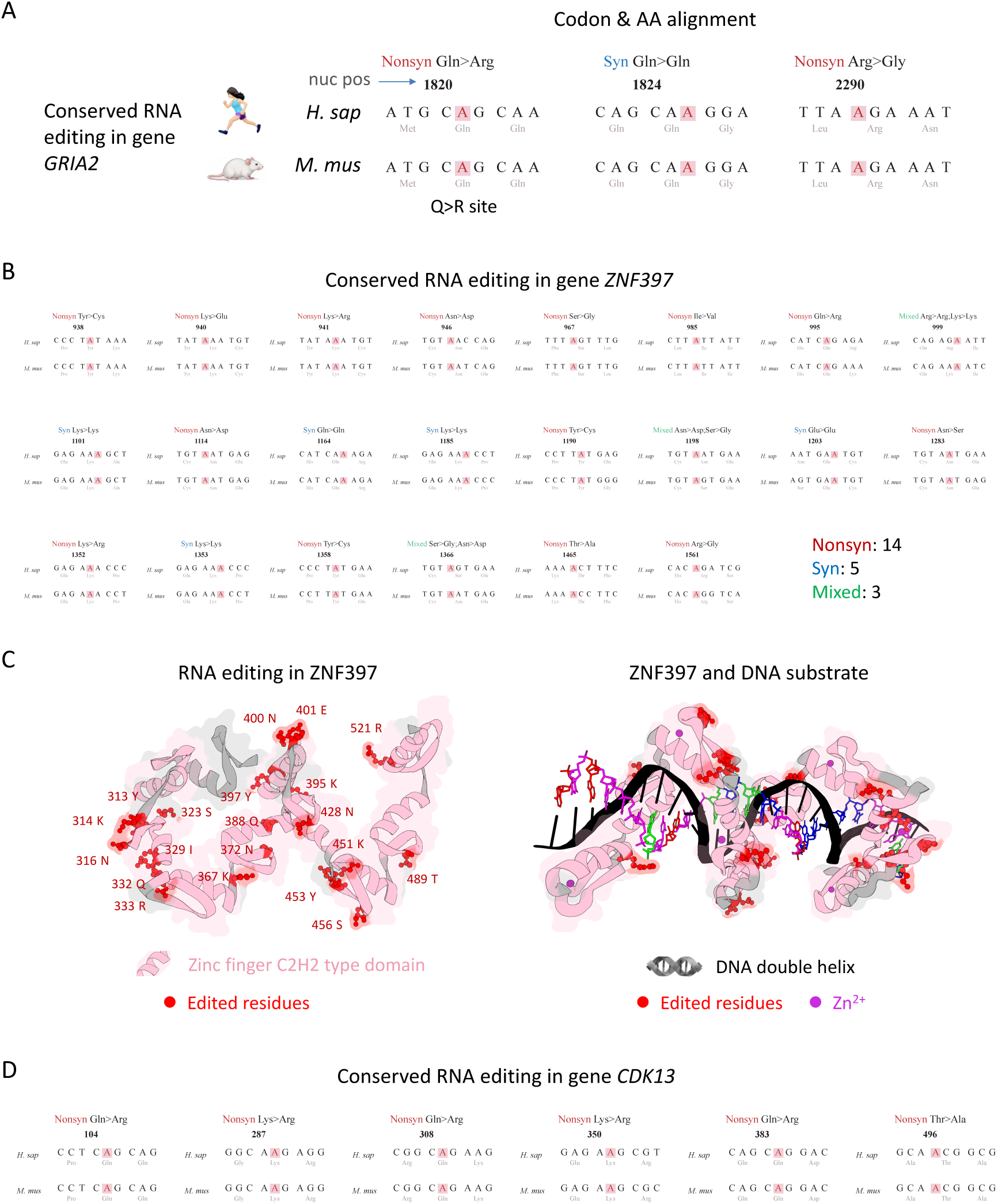
Conserved editing sites between human and mouse. (A) Alignment of conserved RNA editing sites in gene *GRIA2*. Focal editing sites are in red. Annotation and nucleotide position (relative to CDS start) of editing sites are shown. (B) Demonstration of conserved RNA editing sites in gene *ZNF397*. (C) Structural demonstration of human ZNF397, edited residues (in red), and its potential interaction with dsDNA template and Zn^2+^ ion. (D) Demonstration of conserved RNA editing sites in gene *CDK13*.

The output is a site-level table in which each row represents a conserved editing site across the analyzed species. For each species, the table records the corresponding CDS coordinates, codon sequences, and the position of the editing site within the codon (codon phase), together with other relevant annotations. We additionally provide the script add_cds_sites_genomic_coordinates.py, which converts CDS coordinates back to absolute genomic coordinates and appends these coordinates to the output table. These results can be used directly for customized downstream analyses or supplied to the subsequent visualization module for graphical representation of conserved RNA editing sites.

We show examples of transcripts harboring multiple conserved RNA editing sites (**Figure 4** and **Supplementary Figure S3**). *ZNF397* encodes a centromere-associated protein containing a SCAN domain and C2H2-type zinc finger domains, with potential roles in transcriptional regulation (31). We identified 22 conserved RNA editing sites in *ZNF397*, most of which were located within its C2H2 zinc finger domains and seems to interact with DNA substrate (**Figures 4B** and **4C**).

*CDK13* encodes a serine/threonine protein kinase involved in RNA polymerase II-mediated transcriptional regulation and RNA processing. It can regulate RNA splicing through the phosphorylation of the splicing factor SRSF1 (32). Notably, it was reported that the Q103R RNA editing event in *CDK13* was associated with hepatocellular carcinoma (33). Functional experiments have further demonstrated that, compared with wild-type CDK13, the Q103R-edited form more strongly promotes the proliferation and invasion of thyroid cancer cells, suggesting a potential tumor-promoting role for this editing event (34) (**Figure 4D**). Therefore, our orthology-based screening is able to find functionally essential RNA editing sites conserved across species.

Other genes harboring conserved RNA editing sites also have important biological functions. For example, *H2AC21* encodes a replication-dependent histone H2A variant that constitutes part of the nucleosomal histone octamer and, together with histones H2B, H3, and H4, contributes to DNA packaging and chromatin organization (35,36) (**Supplementary Figure S3**). *MFN1* encodes mitofusin 1, a GTPase localized to the mitochondrial outer membrane that promotes mitochondrial outer membrane fusion through GTP-dependent conformational changes and protein dimerization, thereby contributing to the maintenance of mitochondrial network architecture and function (37) (**Supplementary Figure S3**).

### Module 6: visualization of conserved RNA editing sites

KOBE provides a built-in visualization module, as illustrated in the preceding results. Following orthology-based mapping of RNA editing sites across multiple species, the module identifies editing sites conserved in at least two species and generates nucleotide and amino acid sequence alignments spanning three codons centered on each editing site across all analyzed species. These alignments are compiled into a single PDF file, with one page per gene. If a gene contains multiple conserved editing sites, all such sites are displayed on the same page (an example is shown in **Figure 4B**). In the human-mouse comparison, which involves only two species, the resulting PDF displays editing sites detected in both species, with editing positions highlighted in different colors within the aligned sequences.

However, evolutionary studies usually investigate more species and focus on the deeply conserved editing sites (38). To evaluate the applicability of KOBE to a broader range of taxa, we further analyzed conserved RNA editing sites across three hymenopteran insects and the fruit fly *Drosophila melanogaster*. The dataset for the red imported fire ant, *Solenopsis invicta*, comprised 132 coding-sequence (CDS) editing sites identified using the preceding modules. The CDS editing sites of the leaf-cutting ant *Acromyrmex echinatior* were obtained from a previous study (39), those of the honeybee *Apis mellifera* were derived from our earlier work (40), and those of *Drosophila melanogaster* were compiled from multiple sources in our previous study (41). KOBE identified 37 RNA editing sites conserved in at least two of these four species (**Figure 3B**), including 35 nonsynonymous sites, one synonymous site, and one mixed (MIX) site. Notably, two clustered recoding sites in *qvr* (*quiver*; FBtr0114575, also known as *sleepless*), a gene involved in regulating sleep and neuronal excitability (42), were highly conserved across all four insect species (**Figure 5A**).

**Figure 5.**
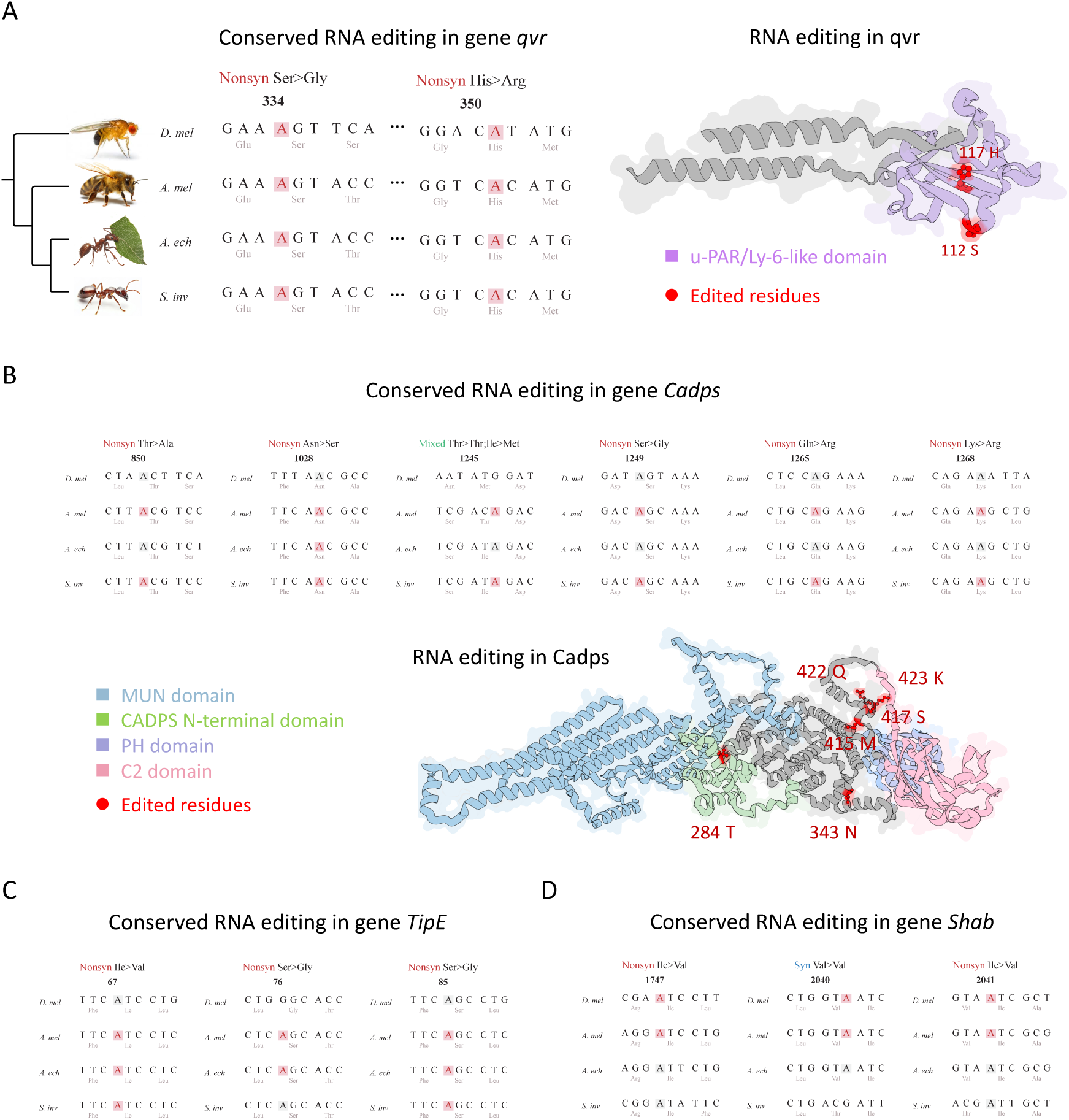
Sequence alignments and protein structures of conserved RNA editing sites across four insect species. (A) Conserved editing sites and protein structure of *D. melanogaster qvr* (*quiver*). Focal editing sites are labeled by red squares in the alignments. (B) Conserved editing sites (in red) and protein structure of *D. melanogaster Cadps*. (C) Conserved editing sites in *tipE*. (D) Conserved editing sites in *Shab*. The figure style is identical to previous demonstration.

Based on the amino acid changes (AA_change) associated with editing across species, KOBE classifies conserved sites into three categories. Sites exhibiting the same nonsynonymous amino acid substitution in all species with detectable editing are classified as Nonsyn, whereas sites exhibiting synonymous changes consistently across these species are classified as Syn. Sites showing different editing consequences among species, regardless of whether these involve synonymous or nonsynonymous changes, are classified as MIX. For example, we found that six editing sites in gene *Cadps* were conserved across Hymenoptera species (**Figure 5B**), while all six editing events can recode protein, one site has different codon contexts in different species, a phenomenon called “conserved editing with non-conserved recoding” (43), and this site was therefore classified as MIX like previously defined. Similarly, we demonstrate two additional genes with conserved editing sites, *TipE* (encoding a subunit of the sodium channel, **Figure 5C**) and *Shab* (encoding a subunit of the potassium channel, **Figure 5D**), which has been reported with neuronal editing signature by previous insect studies (44,45).

Notably, KOBE allows users to specify the vertical order of species in the sequence alignments, displaying only species names without an accompanying phylogenetic tree. This design reflects the fact that many species selected for comparative RNA editing analyses have well-established phylogenetic relationships, rather than unresolved relationships among closely related taxa. Therefore, users are encouraged to arrange species according to their preferred order for visualization. For users unfamiliar with the phylogenetic relationships among the input species, the KOBE manual provides commands for phylogenetic tree inference using OrthoFinder (see **Materials and Methods**). Nevertheless, even when a phylogenetic tree is provided, the visualization module uses only the top-to-bottom ordering of species in the tree, without displaying the tree itself (like those shown in **Figure 4B** and **Figure 5B-D**).

### Module 7: recovering orthologous editing sites missed by *de novo* identification

Orthology-based mapping of known RNA editing sites across multiple species not only enables the identification and visualization of conserved editing events but also provides an opportunity to investigate orthologous positions in species where editing has not previously been detected (due to stringent *de novo* identification).

To illustrate this functionality, we used the four insect species described above as examples. In *D. melanogaster*, a known RNA editing site occurs in the *l*(*1*)*G0196* (*lethal-1 G0196*) gene (FBtr0299526:4987), whereas no corresponding editing site had been identified by conventional *de novo* analysis in the honeybee *Apis mellifera* (40). However, by examining 12 publicly available honeybee brain RNA-seq datasets downloaded from NCBI, we detected reliable A-to-I(G) editing signals at the orthologous position (**Figure 6A**, **Materials and Methods**). Importantly, this “newly recovered” editing event had already been validated by Sanger sequencing in our previous study (46), providing independent evidence that the observed RNA sequence variation was not attributable to read misalignment or sequencing errors (**Figure 6A**).

**Figure 6.**
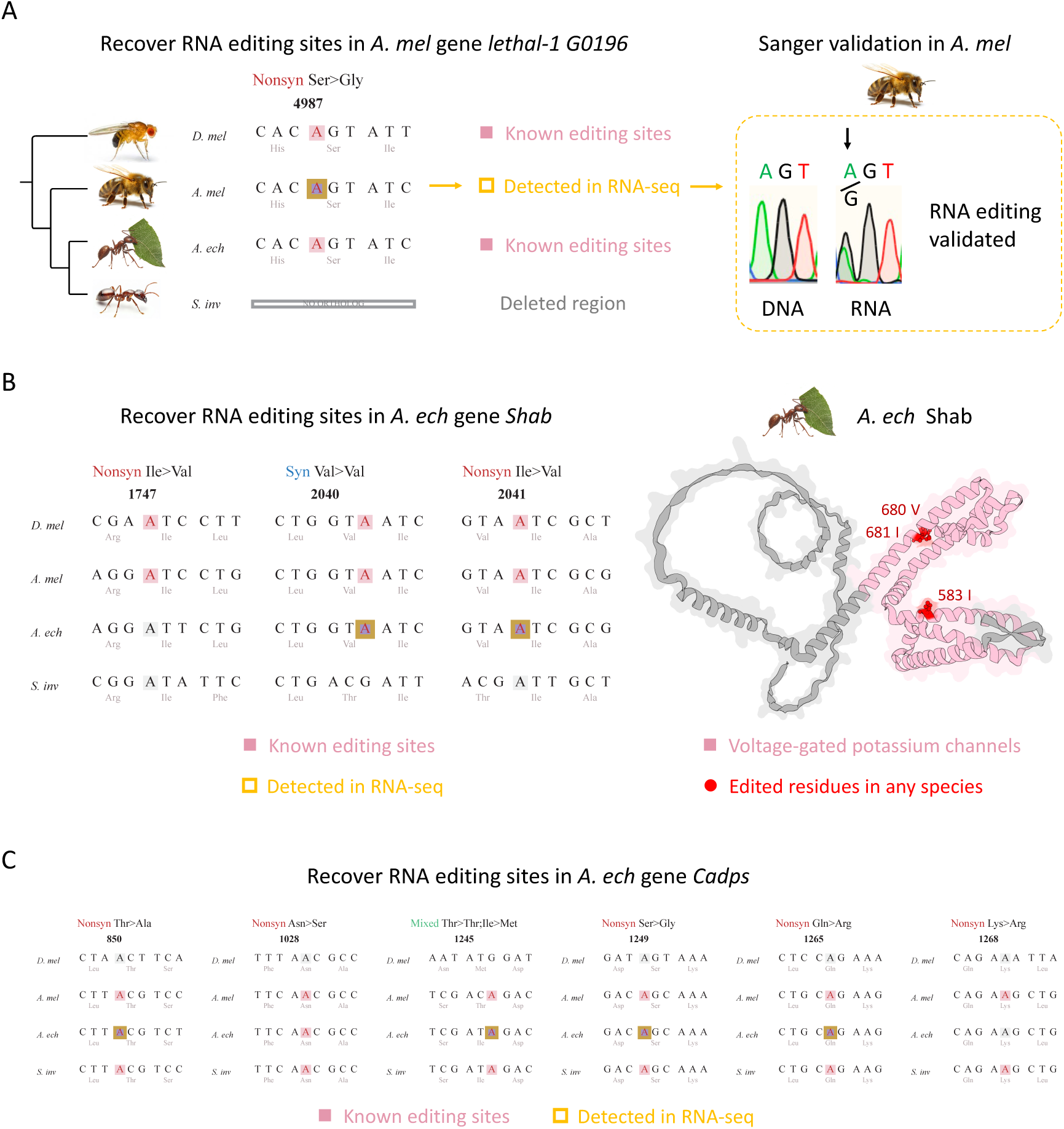
Visualization of orthologous RNA editing sites recovered across four insect species. Representative examples of previously undetected editing sites recovered through orthology-guided analysis, together with their corresponding sequence alignments and protein structures where applicable. Newly recovered sites are labeled with gold squares in the alignments. (A) Recovery of an editing site in the *lethal-1 G0196* gene of *Apis mellifera*. (B) Recovery of two editing sites in the *Shab* gene of *A. echinatior*. Recovered sites are labeled in the alignments, while in the structure all three editing sites were labeled in red. (C) Recovery of editing sites in the *Cadps* gene of *A. echinatior*.

Using the same strategy, KOBE recovered numerous additional candidate editing sites that had been missed by conventional *de novo* identification. Specifically, analysis of nine publicly available RNA-seq samples from *A. echinatior* recovered 286 previously unreported candidate sites (**Supplementary Table S5**), including two sites in the *Shab* gene (**Figure 6B**). These sites were retained when at least one sample with A/G read coverage exhibited a nonzero editing level. Moreover, we also have multiple newly recovered sites in *A. echinatior Cadps* gene (**Figure 6C**). It suggests that the *Cadps* editing sites might be highly conserved across Hymenoptera, while previous *A. echinatior* studies missed several candidates due to stringent *de novo* identification (39). Next, applying the same criterion to 12 RNA-seq datasets from *A. mellifera* and two datasets from *S. invicta* recovered 576 and 157 candidate editing sites, respectively (**Supplementary Table S5**).

These results suggest that conventional *de novo* RNA editing identification may overlook genuine editing events because of stringent filtering criteria or low editing levels in the sampled tissues. Nevertheless, such sites may have already been identified at orthologous positions in other species. By combining cross-species orthology-based mapping with publicly available RNA-seq data, KOBE enables targeted examination of editing signals at these positions without requiring matched DNA-seq data. This complementary strategy can therefore expand the detectable RNA editing repertoire, particularly for lowly edited sites or species with limited sequencing resources.

For Module 7, users provide the same core inputs required for the orthology-based mapping workflow described in the preceding modules, including the longest CDS sequences (longest_cds.fa) and RNA editing-site lists for the analyzed species. In addition, users provide RNA-seq FASTQ files and a sample information table for the target species of interest (**Table 4**). The module automatically aligns RNA-seq reads to the corresponding CDS sequences and examines editing signals at orthologous positions identified through CDS sequence alignment. The resulting output records reference and alternative allele read counts at each candidate CDS position, together with an annotation indicating whether that position was included in the original editing-site list of the target species. This information allows users to distinguish previously annotated editing sites from newly recovered candidate sites. KOBE also provides auxiliary scripts for visualizing the newly recovered orthologous editing sites.

**Table 4.** Input file specifications for Module 7: Recovery of orthologous editing sites.

| **Sample id** | **Individual** | **Species** | **Type** | **fq1** | **fq2** | **ref** |
|---|---|---|---|---|---|---|
| H3_worker_head2 | H3_worker | invicta | RNA | path/to/find_back_data/Sinv_data/H3_worker_head2_1.fq.gz | path/to/find_back_data/Sinv_data/H3_worker_head2_2.fq.gz | path/to/ortho_edit_data/Hym_Solenopsis_invicta_longestcds.fasta |
| **Sample id** | **Individual** | **Species** | **Type** | **fq1** | **fq2** | **ref** |
| N1_worker_head2 | N1_worker | invicta | RNA | path/to/find_back_data/Sinv_data/N1_worker_head2_1.fq.gz | path/to/find_back_data/Sinv_data/N1_worker_head2_2.fq.gz | path/to/ortho_edit_data/Hym_Solenopsis_invicta_longestcds.fasta |

Notably, the target species for which RNA-seq data are provided does not necessarily require a pre-existing RNA editing-site list. As long as orthologous positions can be established using editing sites identified in other species, this strategy can be applied to transcriptomic datasets from species without prior RNA editing annotations. For example, in **Figure 6**, even we do not provide the know editing list of *A. echinatior*, there will be still many newly identified editing sites in this species when looking at its RNA-seq data. Thus, Module 7 extends the utility of orthology-based analysis beyond the characterization of known conserved sites, enabling the discovery of potential RNA editing events in previously unexplored species.

### Module 8: Auxiliary scripts, annotation of RNA editing sites using canonical transcripts

Module 8 integrates a collection of auxiliary scripts that support various steps of RNA editing analysis. For example, following the identification of RDDs, functional annotation is performed using SnpEff. The input is a VCF file containing the genomic coordinates of candidate sites, and the output retains the original variant information while adding functional annotations, including the affected genes, transcripts, and predicted consequences.

An important consideration during this process is the selection of a canonical transcript for each gene. Because RNA editing sites are initially identified using genomic coordinates, the same genomic position may have different functional annotations depending on the transcript isoform. For example, a site located within the UTR of one transcript may fall within the CDS of another transcript (47). When annotating editing sites independently, users may retain all possible annotations across transcript isoforms, which is generally acceptable for single-species analyses. However, because KOBE primarily focuses on cross-species comparisons of RNA editing sites, a consistent and unique representative transcript is required for each gene.

To address this issue, KOBE provides a script that processes the original GTF annotation file and selects the transcript with the longest CDS for each protein-coding gene, while retaining the longest transcript for other genes. The resulting annotation is then used to build a customized SnpEff database, ensuring that RNA editing sites are annotated against a single representative transcript per gene. This strategy facilitates consistent coordinate conversion, functional annotation, and downstream orthology-based comparisons across species. Additional auxiliary scripts and their functionalities are described in Module 8 of the KOBE documentation.

Overall, building upon established methods and existing software for conventional RNA editing analyses, KOBE introduces an automated framework for comparative evolutionary genomics of RNA editing sites across multiple species. By integrating editing-site identification, functional annotation, differential editing analysis, orthology-based mapping, conservation visualization, and recovery of previously undetected candidate sites, KOBE substantially facilitates cross-species RNA editing research. As the evolutionary conservation of RNA editing becomes more extensively investigated, KOBE is expected to contribute to a deeper understanding of the biological functions and evolutionary significance of RNA editing.

### Additional applications of KOBE beyond RNA editing

Although KOBE is primarily designed for analyzing the evolutionary conservation of RNA editing sites, its underlying computational framework operates on variant information, including genomic coordinates and nucleotide substitutions, typically represented in VCF format. Therefore, KOBE could theoretically be extended to investigate orthologous single-nucleotide polymorphism (SNP) sites shared between different species by identifying their intersections at homologous genomic positions.

This potential application is biologically meaningful because shared ancestral polymorphisms maintained across speciation events, commonly referred to as *trans*-species polymorphisms (TSPs), can provide important insights into evolutionary processes. Such polymorphisms may originate before species divergence and persist in descendant lineages, potentially through long-term balancing selection. Investigating these shared variants can therefore help elucidate the roles of ancestral genetic variation and natural selection in population divergence and speciation (48). Accordingly, extending KOBE to comparative analyses of SNPs represents another promising application of the toolkit in evolutionary genomics.

## Discussion

Darwinian evolutionary theory posits that extant organisms descended from common ancestors and subsequently accumulated genetic differences, leading to evolutionary divergence and diversification. Thus, both variation and conservation are fundamental aspects of evolution, and an exclusive focus on either dimension may introduce biases into our understanding of evolutionary processes. The same principle applies to RNA editing. The evolutionary significance of particular adaptive RNA editing events may lie in their ability to “respond to myriad changes with constancy” (9), where constancy refers to the deep evolutionary conservation of genomic adenosines at editing sites across species, and myriad changes refers to the flexible regulation of RNA editing levels under different biological conditions. Most existing RNA editing tools primarily address technical challenges, particularly editing-site identification, while a smaller subset focuses on condition-specific variation through differential editing analysis across samples. In contrast, systematic computational tools for investigating the cross-species conservation of RNA editing remain largely unavailable. This imbalance limits our understanding of the dual nature of RNA editing, potentially directing research attention toward the functions of individual editing events while overlooking a more fundamental evolutionary question: What advantages does RNA editing offer over DNA mutations?

In this study, we developed KOBE, an integrated toolkit designed to address both dimensions of RNA editing. On the one hand, KOBE incorporates established functionalities of existing RNA editing software, including de novo editing-site identification, extraction of editing signals at known sites, and differential RNA editing analysis. On the other hand, and more importantly, KOBE introduces an orthology-based framework for comparing RNA editing sites across multiple species. This framework enables the identification of evolutionarily conserved and species-specific editing sites, as well as the examination of potential editing signals in a target species based on known editing sites in other species. Importantly, representative editing sites recovered through this strategy were validated by Sanger sequencing, supporting the reliability of orthology-guided recovery. The key distinction between KOBE and existing tools, which also motivated its development, is its explicit consideration of the complementary dimensions of RNA editing: condition-dependent flexibility (changes) and cross-species evolutionary conservation (constancy). These two dimensions are intrinsically connected, as the evolutionary maintenance of an editable genomic adenosine provides the molecular basis for its potential regulation across different biological conditions. From this perspective, evolutionary conservation may be particularly informative because it reflects the long-term preservation of editing potential. By facilitating systematic analyses of both dimensions, KOBE provides a computational framework for further investigating the adaptive and evolutionary significance of RNA editing.

One potential concern regarding the feasibility of orthology-guided recovery is that RNA-seq data alone cannot distinguish RNA editing from underlying genomic variation with certainty. Specifically, although an orthologous position may exhibit an A-to-G signal in the transcriptome of a target species, the absence of matched DNA-seq data prevents definitive exclusion of genomic SNPs. We acknowledge this limitation. Nevertheless, the observation that an orthologous position is a known A-to-I RNA editing site in another species provides additional biological support for prioritizing the corresponding signal as a candidate editing event, although the possibility of a genomic variant cannot be excluded. More importantly, conventional de novo RNA editing identification typically employs stringent filtering strategies to increase the proportion of A-to-G substitutions among detected RDDs, inevitably sacrificing some sensitivity. Several factors may contribute to the omission of genuine editing sites. First, stringent read-alignment requirements may exclude correctly aligned reads. For example, KOBE requires RNA-seq alignments to be supported by both STAR and BWA, while other approaches may incorporate additional alignment verification using BLAST-like methods to minimize misalignment artifacts (39). Although such strategies improve alignment reliability, they may also remove correctly mapped reads containing genuine editing signals. Second, conventional identification generally requires sufficient DNA-seq coverage and the absence of detectable genomic variation at candidate positions. Consequently, sites with insufficient DNA-seq coverage may be excluded even when genuine RNA editing occurs. Third, RNA editing is often tissue- or condition-specific, and sites exhibiting little or no editing in the samples used for de novo identification may be edited under other biological conditions. Fourth, requiring an RDD to be supported by multiple independent samples can improve the reliability and A-to-G enrichment of the resulting candidate set, but may substantially reduce the number of retained sites. Collectively, these factors illustrate an inherent trade-off between sensitivity and specificity in conventional de novo RNA editing identification. Therefore, the omission of genuine editing sites is not unexpected, and orthology-guided recovery represents a reasonable complementary strategy for retrieving potentially overlooked editing events.

One may also be curious that whether KOBE outperforms other similar tools/software. First, as we have explained, the main novelty of KOBE, the cross-species editome analysis, is not incorporated in any existing tools and therefore the comparison between different tools is not feasible. Second, for the *de novo* identification of RNA editing sites, the A>G% is an essential parameter measuring the accuracy of RNA editing calls. However, software like REDItools typically relies on pre-aligned BAM files (14), and reads mapping is actually the most crucial and personalized step affecting false positive rates (25,49). Moreover, requiring an RDD to appear in multiple samples can increase the accuracy, but again this is a personalized step rather than a process incorporated in the software. As a consequence, the cross-software comparison is not testing the power of different tools, but relying on how the users align their sequencing reads and filter the subsequent results.

Overall, KOBE integrates essential functionalities of existing RNA editing analysis tools while introducing automated modules for cross-species conservation and evolutionary analyses, thereby addressing both technical challenges and fundamental biological questions in RNA editing research. Its built-in visualization capabilities, streamlined installation procedures, and highly automated workflows further reduce the bioinformatics expertise required for comparative analyses. By bridging condition-specific variation and evolutionary conservation within a unified computational framework, KOBE provides a comprehensive and accessible toolkit for RNA editing researchers. We anticipate that KOBE will facilitate broader investigations into the biological significance of RNA editing and contribute to advances in comparative and evolutionary genomics.

## Materials and Methods

### Data acquisition

For data sources, please refer to the “**Availability of data and materials**” section for details.

### Mapping the RNA-seq and DNA-seq data

RNA-seq and DNA-seq libraries were subjected to quality control using fastp v0.21.0 (50), with reads shorter than 150 bp discarded (the minimum length can be designated by users). DNA-seq reads were mapped to the reference genome using BWA-MEM v0.7.17-r1198 (51) with default parameters. PCR duplicates were removed using Sambamba v1.0.1. RNA-seq reads were mapped using STAR v2.7.9a (52) in two-pass mode and BWA-MEM v0.7.17-r1198. After retaining uniquely mapped reads, PCR duplicates were removed using Picard v2.27.5 (http://broadinstitute.github.io/picard/). RNA-seq BAM files were further processed using the GATK v4.3.0.0 (53) SplitNCigarReads workflow to process reads spanning splice junctions.

### Identification of RNA editing sites

RNA editing sites were identified using a previously described RNA-DNA difference (RDD)-based strategy (44). Candidate variants were identified from RNA-seq and matched DNA-seq data. For each candidate site, reference and alternative base read counts were obtained from RNA-seq data, and a binomial test was used to assess whether the alternative-base signal exceeded the expected sequencing-error background (25). The sequencing error rates were retrieved from previous studies (54) but can be designated by users as we describe below. Benjamini-Hochberg correction was applied to control the false discovery rate (FDR) (55).

Matched DNA-seq libraries from the same individual were used to exclude potential genomic variants. For each candidate site, all DNA-seq libraries associated with an individual were required to have a coverage of at least 10 and a DNA-based FDR greater than 0.05. An individual was considered to pass DNA background screening only when all its DNA-seq libraries (if more than one) met both the coverage and FDR criteria.

RNA editing sites were then identified independently for each individual using the corresponding RNA-seq data. Each RNA-seq sample was evaluated independently, and a sample was considered supportive when its coverage was at least 3 and its RNA-based FDR was below 0.01. Finally, candidate sites detected in at least two independent RNA-seq samples were considered RNA editing sites.

For example, if we only have one individual with one DNA-seq and two RNA-seq libraries, then we require the DNA-seq pass the DNA coverage and FDR cutoffs, and both RNA-seq libraries pass the RNA coverage and FDR cutoffs. In another case, if we have two individuals, each with a pair of matched DNA-seq and RNA-seq (like the *S. invicta* case in **Table 1**), then because we require at least two RNA-seq samples pass the cutoffs, and the two RNA-seq libraries come from two individuals, then we should require both individuals meet the DNA-seq and RNA-seq cutoffs.

All filtering thresholds, including coverage, FDR, minimum RNA-seq sample support, and sequencing error rate, are user-configurable according to the requirements of individual analyses.

For genic regions, the transcribed strand was determined from gene annotation (GTF file), and A-to-I editing was represented as A-to-G on the transcript strand. For intergenic regions, where the transcribed strand was unknown, both A-to-G and reverse-complementary T-to-C signals relative to the reference genome were retained as A-to-I candidates.

In this study, *de novo* RNA editing identification was performed in two *S. invicta* worker individuals (H3_worker and N1_worker, **Table 1**), each with matched DNA-seq and RNA-seq libraries. DNA-seq data from each individual were used to exclude genomic variants from the corresponding RNA-seq data. The high A-to-G signal suggests that our scheme is generally reasonable. Moreover, as we have stated, the *de novo* identification module is not “compulsory”, if the users have their own identification pipeline, they are free to skip our modules.

### Identification of homolog-guided conserved RNA editing sites

KOBE identifies homolog-guided RNA editing candidates through cross-species protein similarity searches and codon-aware sequence alignments. For each species in a user-defined comparison set, proteins containing CDS RNA editing sites are used as queries against the complete protein sets of the other species using DIAMOND v2.1.10.164 (56). For each query protein, only the best hit in each target species is retained using an E-value threshold of 1 × 10^-5^, establishing cross-species protein correspondences for downstream comparative analyses of CDS RNA editing.

Homologous proteins are subsequently aligned with MAFFT v7.158b (57), and the corresponding CDS sequences are codon-aligned according to the protein alignments while preserving codon phase. The resulting alignments are used to establish corresponding CDS positions of RNA editing sites across species. To reduce redundancy, records representing identical or nested sets of cross-species site correspondences are consolidated, retaining one representative for identical sets and the record with the largest correspondence set for nested sets.

In this study, this workflow was independently applied to two comparison sets: two mammals (human and mouse) and four insect species (*Drosophila melanogaster*, *Apis mellifera*, *Acromyrmex echinatior*, and *Solenopsis invicta*).

### Visualization of conserved RNA editing sites

KOBE visualizes homolog-guided RNA editing sites according to their cross-species positional correspondences. Users can specify the minimum number of species required for an orthologous editing site group to be included in the visualization. The default minimum number of species is two, because the users may only have two species for comparison. This criterion can be based on originally detected editing records. Representative transcript selection can be controlled using a predefined source priority, and GTF annotations can optionally be provided to map CDS editing positions to their corresponding genomic coordinates.

In this study, initial conservation visualization was performed separately for two species sets: the human-mouse set and the four-insect set. Within each set, orthologous editing site groups with originally detected editing records in at least two species were retained.

### Orthology-guided RNA editing site recovery

KOBE further supports RNA-seq-guided recovery of homolog-predicted editing sites. The core idea is that *de novo* identification of editing sites is usually stringent (in order to reduce false positive editing calls), then there is a trade-off between quantity and quality. Stringent cutoffs produce higher A-to-G fraction but possibly lower number of total sites. Moreover, the tissue(s) used for *de novo* identification may not represent the entire RNA editome, and the omission of editing sites might be inevitable. KOBE’s recovery module aims to retrieve the sites missed by *de novo* identification, with the aid of editing information from other species.

Candidate CDS positions established through orthology analysis are used to guide the recovery of editing evidence from RNA-seq data. After read quality control, reads are aligned against longest-CDS reference sequences, followed by BAM sorting and Picard-based duplicate removal. Reference A and alternative G read counts are extracted at candidate positions, and editing levels are calculated for individual RNA-seq libraries.

Sites supported by the specified minimum number of RNA-seq samples are retained. Sites already present in the original species’ editing site list are classified as known sites, whereas newly supported sites absent from the species’ own editing list are classified as novel editing (newly recovered) sites.

In this study, RNA-seq-guided site recovery was applied to three of the four insect species (*A. mellifera*, *A. echinatior*, and *S. invicta*). *D. melanogaster* has a well-documented list of editing sites and was used in the orthology analysis for providing an editing candidate list, and was also included in the subsequent comparative visualization, but was not subjected to RNA-seq-guided site recovery.

### Integration and visualization of newly recovered editing sites

KOBE integrates newly recovered novel editing sites into the original annotated homolog-guided editing site dataset and generates updated cross-species conservation visualizations. In the conservation and visualization modules, a minimum number of edited species (default: two) was require to generate the alignment plot. In this recovery module, users can choose whether this minimum number is determined by the number of species with originally detected editing records or by the updated number of species after incorporating newly recovered sites. An example is provided below.

In this study, newly recovered novel editing sites from the three insect species were integrated into the original four-species homolog-guided dataset. The minimum species criterion was based on the number of species with originally detected editing records, with groups represented in at least two species retained. Newly recovered sites were incorporated into the final visualization without changing the original edited species counts used for filtering. The updated plots therefore included both originally detected and newly recovered editing sites across the four insect species. Take the *Shab* p.681 (c.2041) Ile>Val recoding site for instance, originally it has two species, *D. melanogaster* and *A. mellifera*, known to edit this position; then with cutoff = 2 species, this site can be visualized, but not with cutoff = 3 species. However, after recovery, editing signal was detected in *A. echinatior*, then the users can choose to use the number of post-recovery edited species as the cutoff, and this site can be visualized under cutoff = 3 species.

### Protein structure visualization

The homology model of human ZNF397 (UniProt accession: Q8NF99) was retrieved from the ModBase database. The model was generated using MODELLER, with PDB structure 5WJQ (chain C) as the template. The full-length protein sequence corresponding to transcript ENST00000330501.12 (*ZNF397*) was submitted to the SWISS-MODEL server for homology modeling using PDB structure 5WJQ as the template. The resulting model covered residues 280-532 and was aligned with chain C of the template using the “align” command in PyMOL, while DNA strands from the template were retained for visualization of the protein-DNA complex.

The FBtr0307333 (encoding Cadps), FBtr0114575 (encoding qvr), and AECH14647-RA (encoding Shab) structures were predicted using AlphaFold Server (58), with random seed 123. FBtr0307333 only residues 200-1284 were visualized, as this region encompassed all identified RNA editing sites and predicted protein domains. Protein domains were predicted using the InterPro online server (https://www.ebi.ac.uk/interpro/). Structures were visualized using PyMOL (https://github.com/schrodinger/pymol-open-source).

### Differential RNA editing analysis

Differential analysis is not the main novelty of KOBE. But in order to achieve a user-friendly and highly integrated toolkit, KOBE incorporates such a Module. Generally, KOBE performs pairwise differential RNA editing analysis using sample-level A and G read counts at candidate editing sites. KOBE implements four statistical approaches: Student’s t-test, Fisher’s exact test, REDIT-LLR (22), and REDIT-Regression (22). A minimum read coverage can be specified for individual samples, and multiple-testing correction is applied to identify differentially edited sites according to a user-defined FDR threshold.

In this study, differential RNA editing analysis was performed in *A. mellifera* using 12 RNA-seq samples, comprising six Nurse (N)-group samples and six Forager (F)-group samples (N = 6, F = 6) (59). Both known and newly recovered editing sites with editing signals in at least one of the 12 samples were included. A sample was considered valid for a given editing site when its combined A and G read coverage was at least 3. The FDR cutoff was set to 0.1. As stated, this functionality is not the main part of KOBE, and thus we put the demonstrating results in **Supplementary Figures**.

### Genomic base extraction

KOBE provides a genomic base extraction module to retrieve A, C, G, and T read counts at user-specified genomic positions across sequencing samples. Genomic coordinates, reference genomes, and species-specific GTF annotations are used as inputs. Sequencing reads are quality-controlled using fastp and aligned to the reference genome using STAR. The resulting BAM files undergo mapping quality filtering (MAPQ ≥ 10) and duplicate removal using Picard. REDItoolKnown is then used to extract A, C, G, and T read counts at the specified positions.

Per-sample nucleotide counts are merged into a single matrix containing genomic coordinates, strand information, and base counts for all samples. When strand information is unavailable, counts are extracted in the forward-reference orientation and labeled as unknown_forward_reference. The resulting matrix can be used for downstream analyses, including differential RNA editing analysis.

### Utility scripts for data preparation and workflow integration

KOBE provides a collection of utility scripts to facilitate data preparation and integration across analysis modules. These scripts convert data between different formats, generate required input files, and process intermediate results to support downstream analyses. Specifically, they enable the preparation of orthology analysis inputs from genomic coordinates or *de novo* RNA editing results, the conversion of CDS editing positions to genomic coordinates, the transformation of recovered editing site tables into count matrices for differential editing analysis, and the preparation of reference files for SnpEff database construction. By standardizing intermediate data and connecting the outputs of upstream modules to the inputs of downstream modules, these utilities simplify workflow execution and reduce the need for manual data processing.

Finally, within KOBE, Snakemake v9.11.6 (60) was used to orchestrate selected multi-step workflows, including RNA-seq and DNA-seq read mapping, RNA-editing site identification and annotation, and genomic base extraction.

## Acknowledgements

The computational work is supported by High-performance Computing Platform of China Agricultural University. We thank the platform for the computational support.

## Authors’ contributions

Conceptualization & supervision: Y.D.

Data analysis: Y.D and Q.X.

Funding acquisition: Y.D and L.M.

Writing – original draft: Y.D, L.M, Q.X, W.C, and H.L.

Writing – review & editing: Y.D, L.M, Q.X, W.C, and H.L.

All authors approved the submission of this manuscript.

## Availability of data and materials

The publicly available datasets used in the analyses presented in this study were obtained from the following sources.

RNA-seq data for the leaf-cutting ant *Acromyrmex echinatior* were downloaded from the NCBI (https://www.ncbi.nlm.nih.gov/) Sequence Read Archive (SRA; GSE51576). Nine sequencing runs were selected: SRR1015499, SRR1015503, SRR1015507, SRR1015511, SRR1015515, SRR1015519, SRR1015523, SRR1015527, and SRR1015531. These datasets were originally generated by Li et al. (39).

Brain RNA-seq data for the honeybee *Apis mellifera* were downloaded from the NCBI SRA database (SRP011484). A total of 12 sequencing runs (SRR445999-SRR446010) were selected, comprising brain transcriptomic datasets from reverted nurses and foragers. These data were originally published by Herb et al. (59).

RNA-seq data from the heads of red imported fire ants *Solenopsis invicta*, together with matched whole-genome DNA resequencing data from the corresponding individuals, were obtained from our previous study (61). These datasets are publicly available in the Genome Sequence Archive (GSA; https://ngdc.cncb.ac.cn/gsa/) under accession number CRA039616.

The KOBE toolkit has been deposited on GitHub and is publicly available under link: https://github.com/mao1qaz/KOBE. All parameters are introduced in **Supplementary Data S1**.

## Declarations

### Ethics approval and consent to participate

Not applicable.

### Consent for publication

Not applicable.

## References

1. Xin, K., Kang, X., Liu, M., Fan, J., Du, Y., Feng, C. and Liu, H. (2025) Navigating trade-offs: the adaptive significance of A-to-I RNA editing in fungi, bacteria, and animals. Epigenetics Insights, 18, e002.

2. Duan, Y., Xie, Q., Yang, J., Cai, W. and Li, H. (2026) Challenging the prokaryotic MGE-defense origin of eukaryotic RNA editing. mLife, 5, 296–300.

3. Zhang, P., Zhu, Y., Guo, Q., Li, J., Zhan, X., Yu, H., Xie, N., Tan, H., Lundholm, N., Garcia-Cuetos, L. et al. (2023) On the origin and evolution of RNA editing in metazoans. Cell Rep, 42, 112112.

4. Eisenberg, E. and Levanon, E.Y. (2018) A-to-I RNA editing - immune protector and transcriptome diversifier. Nat Rev Genet, 19, 473–490.

5. Liscovitch-Brauer, N., Alon, S., Porath, H.T., Elstein, B., Unger, R., Ziv, T., Admon, A., Levanon, E.Y., Rosenthal, J.J.C. and Eisenberg, E. (2017) Trade-off between transcriptome plasticity and genome evolution in cephalopods. Cell, 169, 191–202 e111.

6. Xu, G. and Zhang, J. (2015) In search of beneficial coding RNA editing. Mol Biol Evol, 32, 536–541.

7. Zak, H., Rozenfeld, E., Levi, M., Deng, P., Gorelick, D., Pozeilov, H., Israel, S., Paas, Y., Paas, Y., Li, J.B. et al. (2024) A highly conserved A-to-I RNA editing event within the glutamate-gated chloride channel GluClalpha is necessary for olfactory-based behaviors in *Drosophila*. Sci Adv, 10, eadi9101.

8. Duan, Y., Cai, W. and Li, H. (2026) Comparative RNA editomics prioritizes candidate adaptive RNA editing sites. The Innovation Insights, 1, 100009.

9. Wang, Z. and Duan, Y. (2025) Fascination with RNA editing: in the lights of evolution and biology. J Mol Evol, 93, 543–552.

10. Yablonovitch, A.L., Deng, P., Jacobson, D. and Li, J.B. (2017) The evolution and adaptation of A-to-I RNA editing. PLoS Genet, 13, e1007064.

11. Du, Y., Wang, C., Zhang, Y. and Liu, H. (2025) Evolutionary origins and adaptive significance of A-to-I RNA editing in animals and fungi. Bioessays, 47, e202400220.

12. Cao, Q., Wang, Y. and Duan, Y. (2026) Dynamic and extensive A-to-I RNA recoding in immunoglobulin shapes myeloid neoplasms transcriptome. J Biol Chem, 302, 111066.

13. Pinto, Y., Buchumenski, I., Levanon, E.Y. and Eisenberg, E. (2018) Human cancer tissues exhibit reduced A-to-I editing of miRNAs coupled with elevated editing of their targets. Nucleic Acids Res, 46, 71–82.

14. Picardi, E. and Pesole, G. (2013) REDItools: high-throughput RNA editing detection made easy. Bioinformatics, 29, 1813–1814.

15. Piechotta, M., Wyler, E., Ohler, U., Landthaler, M. and Dieterich, C. (2017) JACUSA: site-specific identification of RNA editing events from replicate sequencing data. BMC Bioinformatics, 18, 7.

16. Wang, Z., Lian, J., Li, Q., Zhang, P., Zhou, Y., Zhan, X. and Zhang, G. (2016) RES-Scanner: a software package for genome-wide identification of RNA-editing sites. Gigascience, 5, 37.

17. Zhang, Q. and Xiao, X. (2015) Genome sequence-independent identification of RNA editing sites. Nat Methods, 12, 347–350.

18. Liu, Z., Quinones-Valdez, G., Fu, T., Huang, E., Choudhury, M., Reese, F., Mortazavi, A. and Xiao, X. (2023) L-GIREMI uncovers RNA editing sites in long-read RNA-seq. Genome Biol, 24, 171.

19. Gabay, O., Shoshan, Y., Kopel, E., Ben-Zvi, U., Mann, T.D., Bressler, N., Cohen-Fultheim, R., Schaffer, A.A., Roth, S.H., Tzur, Z. et al. (2022) Landscape of adenosine-to-inosine RNA recoding across human tissues. Nat Commun, 13, 1184.

20. Porath, H.T., Carmi, S. and Levanon, E.Y. (2014) A genome-wide map of hyper-edited RNA reveals numerous new sites. Nat Commun, 5, 4726.

21. Zhang, F., Lu, Y., Yan, S., Xing, Q. and Tian, W. (2017) SPRINT: an SNP-free toolkit for identifying RNA editing sites. Bioinformatics, 33, 3538–3548.

22. Tran, S.S., Zhou, Q. and Xiao, X. (2020) Statistical inference of differential RNA-editing sites from RNA-sequencing data by hierarchical modeling. Bioinformatics, 36, 2796–2804.

23. Torkler, P., Sauer, M., Schwartz, U., Corbacioglu, S., Sommer, G. and Heise, T. (2024) LoDEI: a robust and sensitive tool to detect transcriptome-wide differential A-to-I editing in RNA-seq data. Nat Commun, 15, 9121.

24. Roth, S.H., Levanon, E.Y. and Eisenberg, E. (2019) Genome-wide quantification of ADAR adenosine-to-inosine RNA editing activity. Nat Methods, 16, 1131–1138.

25. Xu, Y., Liu, J., Zhao, T., Song, F., Tian, L., Cai, W., Li, H. and Duan, Y. (2023) Identification and interpretation of A-to-I RNA editing events in insect transcriptomes. Int J Mol Sci, 24, 17126.

26. Conti, A., Carnevali, D., Bollati, V., Fustinoni, S., Pellegrini, M. and Dieci, G. (2015) Identification of RNA polymerase III-transcribed Alu loci by computational screening of RNA-Seq data. Nucleic Acids Res, 43, 817–835.

27. Vassetzky, N.S., Borodulina, O.R., Ustyantsev, I.G., Kosushkin, S.A. and Kramerov, D.A. (2021) Analysis of SINE families B2, Dip, and Ves with special reference to polyadenylation signals and transcription terminators. Int J Mol Sci, 22, 9897.

28. Liu, Z. and Zhang, J. (2018) Human C-to-U coding RNA editing is largely nonadaptive. Mol Biol Evol, 35, 963–969.

29. Birk, M.A., Liscovitch-Brauer, N., Dominguez, M.J., McNeme, S., Yue, Y., Hoff, J.D., Twersky, I., Verhey, K.J., Sutton, R.B., Eisenberg, E. et al. (2023) Temperature-dependent RNA editing in octopus extensively recodes the neural proteome. Cell, 186, 2544–2555.

30. Yablonovitch, A.L., Fu, J., Li, K., Mahato, S., Kang, L., Rashkovetsky, E., Korol, A.B., Tang, H., Michalak, P., Zelhof, A.C. et al. (2017) Regulation of gene expression and RNA editing in *Drosophila* adapting to divergent microclimates. Nat Commun, 8, 1570.

31. Bailey, S.L., Chang, S.C., Griffiths, B., Graham, A.N., Saffery, R., Earle, E., Choo, K.H. and Kalitsis, P. (2008) ZNF397, a new class of interphase to early prophase-specific, SCAN-zinc-finger, mammalian centromere protein. Chromosoma, 117, 367–380.

32. Pellarin, I., Dall’Acqua, A., Favero, A., Segatto, I., Rossi, V., Crestan, N., Karimbayli, J., Belletti, B. and Baldassarre, G. (2025) Cyclin-dependent protein kinases and cell cycle regulation in biology and disease. Signal Transduct Target Ther, 10, 11.

33. Dong, X., Chen, G., Cai, Z., Li, Z., Qiu, L., Xu, H., Yuan, Y., Liu, X.L. and Liu, J. (2018) CDK13 RNA over-editing mediated by ADAR1 associates with poor prognosis of hepatocellular carcinoma patients. Cell Physiol Biochem, 47, 2602–2612.

34. Ramirez-Moya, J., Miliotis, C., Baker, A.R., Gregory, R.I., Slack, F.J. and Santisteban, P. (2021) An ADAR1-dependent RNA editing event in the cyclin-dependent kinase CDK13 promotes thyroid cancer hallmarks. Mol Cancer, 20, 115.

35. Luger, K., Mader, A.W., Richmond, R.K., Sargent, D.F. and Richmond, T.J. (1997) Crystal structure of the nucleosome core particle at 2.8 A resolution. Nature, 389, 251–260.

36. Seal, R.L., Denny, P., Bruford, E.A., Gribkova, A.K., Landsman, D., Marzluff, W.F., McAndrews, M., Panchenko, A.R., Shaytan, A.K. and Talbert, P.B. (2022) A standardized nomenclature for mammalian histone genes. Epigenetics Chromatin, 15, 34.

37. Cao, Y.L., Meng, S., Chen, Y., Feng, J.X., Gu, D.D., Yu, B., Li, Y.J., Yang, J.Y., Liao, S., Chan, D.C. et al. (2017) MFN1 structures reveal nucleotide-triggered dimerization critical for mitochondrial fusion. Nature, 542, 372–376.

38. Shoshan, Y., Liscovitch-Brauer, N., Rosenthal, J.J.C. and Eisenberg, E. (2021) Adaptive proteome diversification by nonsynonymous A-to-I RNA editing in coleoid cephalopods. Mol Biol Evol, 38, 3775–3788.

39. Li, Q., Wang, Z., Lian, J., Schiott, M., Jin, L., Zhang, P., Zhang, Y., Nygaard, S., Peng, Z., Zhou, Y. et al. (2014) Caste-specific RNA editomes in the leaf-cutting ant *Acromyrmex echinatior*. Nat Commun, 5, 4943.

40. Duan, Y., Huang, M., Ye, L., Ma, L., Wu, Y., Du, Y., Liu, J., Song, F., Tian, L., Cai, W. et al. (2026) Dynamic A-to-I RNA editing in response to gut microbiome in honeybees. Genome Res, 36, 713–725.

41. Duan, Y., Liu, J., Xu, S., Xie, Q., Ma, L., Song, F., Tian, L., Cai, W., Cao, Q. and Li, H. (2026) A single-cell transcriptome atlas reveals paradoxical monoallelic expression of RNA editing and heterozygous SNPs. Nucleic Acids Res, 54, gkag846.

42. Wu, M., Robinson, J.E. and Joiner, W.J. (2014) SLEEPLESS is a bifunctional regulator of excitability and cholinergic synaptic transmission. Curr Biol, 24, 621–629.

43. Duan, Y., Ma, L., Zhao, T., Liu, J., Zheng, C., Song, F., Tian, L., Cai, W. and Li, H. (2024) Conserved A-to-I RNA editing with non-conserved recoding expands the candidates of functional editing sites. Fly (Austin), 18, 2367359.

44. Duan, Y., Ma, L., Liu, J., Liu, X., Song, F., Tian, L., Cai, W. and Li, H. (2024) The first A-to-I RNA editome of hemipteran species *Coridius chinensis* reveals overrepresented recoding and prevalent intron editing in early-diverging insects. Cell Mol Life Sci, 81, 136.

45. Duan, Y., Zhao, T., Xie, Q., Du, Z., Ma, L., Liu, J., Wang, M., Song, F., Tian, L., Cai, W. et al. (2026) Dynamic transcriptome, proteome, and A-to-I editome are associated with temperature adaptation in the highly invasive lace bug. Chemical Engineering Journal, 538, 176930.

46. Liu, J., Zhao, T., Zheng, C., Ma, L., Song, F., Tian, L., Cai, W., Li, H. and Duan, Y. (2024) An orthology-based methodology as a complementary approach to retrieve evolutionarily conserved A-to-I RNA editing sites. RNA Biol, 21, 29–45.

47. Cao, Q., Wang, Z. and Duan, Y. (2026) Coding regions are rarely predefined in the eukaryotic genomes: a note on simplified models of gene architecture. BMC Genomics, 27, 847.

48. Leffler, E.M., Gao, Z., Pfeifer, S., Segurel, L., Auton, A., Venn, O., Bowden, R., Bontrop, R., Wall, J.D., Sella, G. et al. (2013) Multiple instances of ancient balancing selection shared between humans and chimpanzees. Science, 339, 1578–1582.

49. Wei, L. (2024) *In silico* and experimental approaches for validating RNA editing events in transcriptomes. RNA Biol, 21, 31–36.

50. Chen, S., Zhou, Y., Chen, Y. and Gu, J. (2018) fastp: an ultra-fast all-in-one FASTQ preprocessor. Bioinformatics, 34, 884–890.

51. Li, H. and Durbin, R. (2009) Fast and accurate short read alignment with Burrows-Wheeler transform. Bioinformatics, 25, 1754–1760.

52. Dobin, A., Davis, C.A., Schlesinger, F., Drenkow, J., Zaleski, C., Jha, S., Batut, P., Chaisson, M. and Gingeras, T.R. (2013) STAR: ultrafast universal RNA-seq aligner. Bioinformatics, 29, 15–21.

53. McKenna, A., Hanna, M., Banks, E., Sivachenko, A., Cibulskis, K., Kernytsky, A., Garimella, K., Altshuler, D., Gabriel, S., Daly, M. et al. (2010) The Genome Analysis Toolkit: a MapReduce framework for analyzing next-generation DNA sequencing data. Genome Res, 20, 1297–1303.

54. Chu, Y., Yi, B., Cao, X., Duan, Y. and Cao, Q. (2026) A-to-I RNA editing remodeling across CD11b/CD14/CD16-defined synovial monocyte-macrophage cell states. Human Genomics, 20, 172.

55. Benjamini, Y. and Hochberg, Y. (1995) Controlling the false discovery rate - a practical and powerful approach to multiple testing. J Roy Stat Soc B Met, 57, 289–300.

56. Buchfink, B., Reuter, K. and Drost, H.G. (2021) Sensitive protein alignments at tree-of-life scale using DIAMOND. Nat Methods, 18, 366–368.

57. Katoh, K. and Standley, D.M. (2013) MAFFT multiple sequence alignment software version 7: improvements in performance and usability. Mol Biol Evol, 30, 772–780.

58. Abramson, J., Adler, J., Dunger, J., Evans, R., Green, T., Pritzel, A., Ronneberger, O., Willmore, L., Ballard, A.J., Bambrick, J. et al. (2024) Accurate structure prediction of biomolecular interactions with AlphaFold 3. Nature, 630, 493–500.

59. Herb, B.R., Wolschin, F., Hansen, K.D., Aryee, M.J., Langmead, B., Irizarry, R., Amdam, G.V. and Feinberg, A.P. (2012) Reversible switching between epigenetic states in honeybee behavioral subcastes. Nature Neuroscience, 15, 1371–1373.

60. Koster, J. and Rahmann, S. (2018) Snakemake-a scalable bioinformatics workflow engine. Bioinformatics, 34, 3600.

61. Liu, J., Ma, L., Xie, Q., Cai, W., Li, H., Liu, F., Hou, Y., Peng, L. and Duan, Y. (2026) The neuronal A-to-I RNA editome of *Solenopsis invicta* expands conserved recoding repertoire between two ant species. BMC Genomics, 27, 850.

