## Supplementary Figures for "KOBE: an integrated toolkit for evolutionary genomics analysis on multi-species A-to-I RNA editomes"

### N vs F | Pooled editing levels

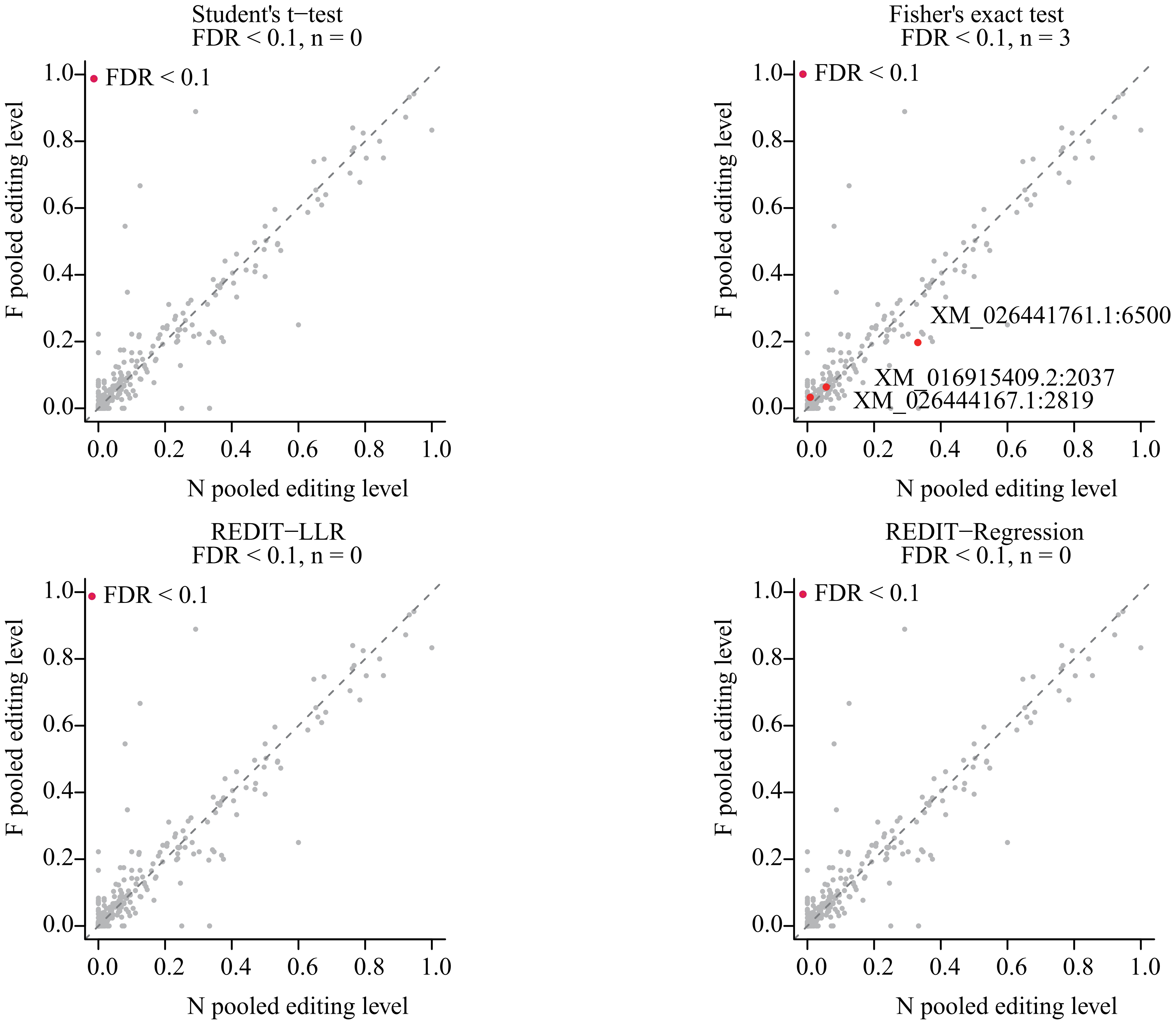


**Supplementary Figure S1**. Differential editing analysis using different schemes. Pooled editing levels (calculated by pooling reads) from different biological replicates were shown in the scatterplots. N: nurse honeybees. F: forager honeybees.

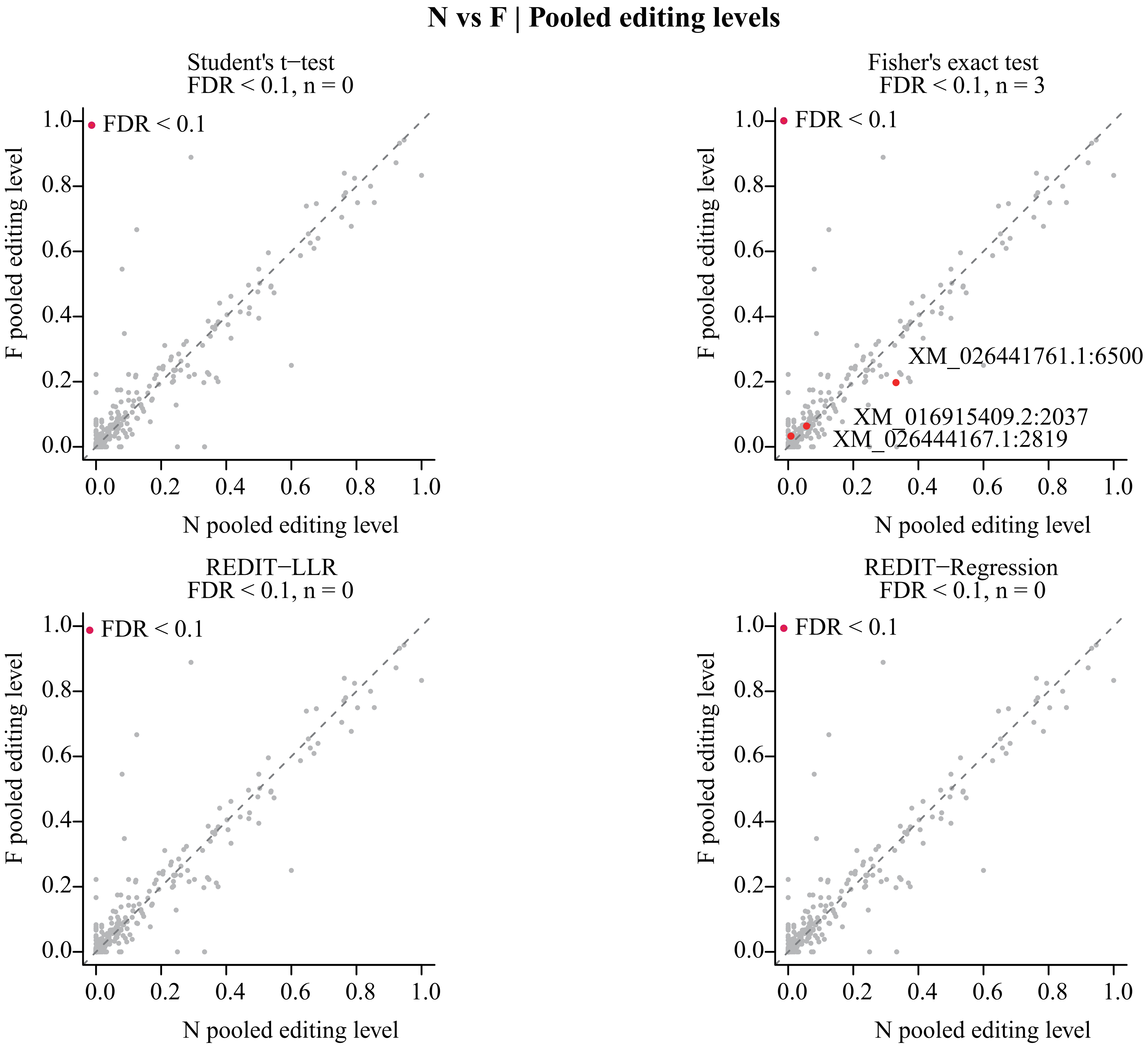


**Supplementary Figure S2**. Differential editing analysis using different schemes. Mean editing levels of different biological replicates were shown in the scatterplots. N: nurse honeybees. F: forager honeybees.

#### *H. sap* ENST00000331128.6 (*H2AC21*)

Number of sites: 8

| | Syn Gln>Gln | Syn Leu>Leu | Nonsyn Asn>Asp | Syn Leu>Leu | Nonsyn Lys>Glu | Nonsyn Lys>Arg | Nonsyn Lys>Arg | Syn Lys>Lys |
|---|---|---|---|---|---|---|---|---|
| | **255** | **258** | **268** | **291** | **355** | **356** | **359** | **360** |
| *H. sap* | CTG CA**A** CTA | CAA CT**A** GCC | AGG **A**AT GAC | AAG TT**A** CTC | CCC **A**AG AAA | CCC A**A**G AAA | AAG A**A**A ACG | AAG AA**A** ACG |
| | Leu Gln Leu | Gln Leu Ala | Arg Asn Asp | Lys Leu Leu | Pro Lys Lys | Pro Lys Lys | Lys Lys Thr | Lys Lys Thr |
| *M. mus* | CTG CA**A** CTA | CAA CT**A** GCT | AGG **A**AC GAT | AAG TT**A** CTA | CCG **A**AG AAA | CCG A**A**G AAA | AAG A**A**A ACG | AAG AA**A** ACG |
| | Leu Gln Leu | Gln Leu Ala | Arg Asn Asp | Lys Leu Leu | Pro Lys Lys | Pro Lys Lys | Lys Lys Thr | Lys Lys Thr |

#### *H. sap* ENST00000263969.9 (*MFN1*)

Number of sites: 7

| | Nonsyn Ile>Val | Nonsyn Gln>Arg | Syn Ser>Ser | Syn Ala>Ala | Nonsyn Lys>Arg | Syn Lys>Lys | Nonsyn Ile>Val |
|---|---|---|---|---|---|---|---|
| | **982** | **989** | **993** | **996** | **1001** | **1002** | **1024** |
| *H. sap* | TGT **A**TC TCG | TCG C**A**G TCA | CAG TC**A** GCA | TCA GC**A** GTG | GTG A**A**A ACA | GTG AA**A** ACA | ACT **A**TC AGA |
| | Cys Ile Ser | Ser Gln Ser | Gln Ser Ala | Ser Ala Val | Val Lys Thr | Val Lys Thr | Thr Ile Arg |
| *M. mus* | TGT **A**TC TCG | TCG C**A**G TCA | CAG TC**A** GCA | TCA GC**A** GTG | GTG A**A**A ACA | GTG AA**A** ACA | ACT **A**TC AGA |
| | Cys Ile Ser | Ser Gln Ser | Gln Ser Ala | Ser Ala Val | Val Lys Thr | Val Lys Thr | Thr Ile Arg |

**Supplementary Figure S3**. Cases of conserved editing sites between human and mouse.
