## Supplementary Data S1 for "KOBE: an integrated toolkit for evolutionary genomics analysis on multi-species A-to-I RNA editomes"

### KOBE v1.0.0

#### Command-line Parameters by Module

*A concise reference to the public command-line options*

This document summarizes the public command-line parameters of KOBE v1.0.0, organized by module. Parameter descriptions are intentionally brief; defaults are shown where defined in the supplied source package.

#### General options

| Parameter | Description |
| --- | --- |
| **`--sif FILE`** | Path to the Apptainer image used to run the module. |
| **`--bind DIR`** | Adds host directory . |
| **`-h, --help`** | Displays command usage and available parameters. |

The --sif and --bind options are listed here as common runtime options and are not repeated in every module table.

#### 1. SnpEff database preparation

##### snpeff_build

Builds a species-specific SnpEff database from a processed GTF and a genome FASTA.

```
snpeff_build --gtf FILE --genome FILE --outdir DIR --sif FILE [--species STRING] [--cores INT] [--force] [--bind DIR ...]
```

| Parameter | Description | Default / requirement |
| --- | --- | --- |
| **`--gtf FILE`** | Input processed GTF annotation. | Required |
| **`--genome FILE`** | Reference genome FASTA. | Required; --fasta is an alias |
| **`--outdir DIR`** | Directory for the SnpEff database. | Required |
| **`--species STRING`** | Species identifier used to name the database. | Optional; may be inferred from filenames |
| **`--cores INT`** | CPU cores used by the build workflow. | Default: 6 |
| **`--force`** | Rebuild an existing species database. | Flag; off by default |

**Note.**If --species is omitted, the species identifier is inferred from the input filenames. The GTF filename must follow <species>_longestCDS.gtf, and the genome FASTA filename must follow <species>.fa, <species>.fasta, or <species>.fna. The extracted species identifiers must match exactly; otherwise, the program exits with an error and prompts the user to unify the filenames or specify --species explicitly.

#### 2. *De novo* editing-site identification

##### denovo_detect_map

Performs read quality control and DNA/RNA mapping for the *de novo* editing-site workflow.

```
denovo_detect_map --samples FILE --ref-dir DIR --out-dir DIR --cores INT [options]
```

| Parameter | Description | Default / requirement |
| --- | --- | --- |
| **`--samples FILE`** | Sample table containing sample_id, sample_name, species, type, fq1 and fq2. | Required |
| **`--ref-dir DIR`** | Reference directory containing <species>.fa and <species>.gtf. | Required |
| **`--out-dir DIR`** | Mapping work/output directory. | Required |
| **`--cores INT`** | Total Snakemake CPU limit. | Required |
| **`--fastp-threads INT`** | Threads allocated to each fastp task. | Default: 10 |
| **`--bwa-threads INT`** | Threads allocated to each BWA task. | Default: 15 |
| **`--star-threads INT`** | Threads allocated to each STAR task. | Default: 15 |
| **`--samtools-sort-threads INT`** | Threads used for samtools sorting. | Default: 10 |
| **`--sambamba-threads INT`** | Threads used for Sambamba sorting. | Default: 20 |
| **`--fastp-n-base-limit INT`** | Maximum number of N bases allowed by fastp. | Default: 5 |
| **`--fastp-qualified-quality-phred INT`** | Phred quality threshold for qualified bases. | Default: 15 |
| **`--fastp-unqualified-percent-limit INT`** | Maximum percentage of unqualified bases. | Default: 50 |

| Parameter | Description | Default / requirement |
| --- | --- | --- |
| `--fastp-length-required INT\|none\|off` | Minimum read length; none/off omits the explicit fastp -l setting. | Default: 150 |
| `--fastp-average-qual INT` | Minimum average read quality. | Default: 0 |
| `--fastp-disable-length-filtering` | Disable fastp length filtering. | Flag |
| `--fastp-enable-length-filtering` | Enable fastp length filtering. | Flag; default |
| `--fastp-disable-trim-poly-g` | Disable poly-G trimming. | Flag; default |
| `--fastp-enable-trim-poly-g` | Enable poly-G trimming. | Flag |
| `--fastp-disable-adapter-trimming` | Disable adapter trimming. | Flag |
| `--fastp-enable-adapter-trimming` | Enable adapter trimming. | Flag; default |
| `--fastp-detect-adapter-for-pe` | Enable adapter detection for paired-end reads. | Flag |
| `--fastp-no-detect-adapter-for-pe` | Disable paired-end adapter detection. | Flag; default |
| `--star-sjdb-overhang INT` | STAR splice-junction database overhang. | Default: 149 |
| `--star-limit-genome-generate-ram INT` | STAR genome-generation RAM limit, in bytes. | Default: 60000000000 |
| `--star-limit-bam-sort-ram INT` | STAR BAM-sorting RAM limit, in bytes. | Default: 12884901888 |
| `--sambamba-sort-memory STRING` | Memory assigned to Sambamba sorting (e.g. 8G). | Default: 6G |
| `--sambamba-overflow-list-size INT` | Sambamba overflow-list size. | Default: 10000000 |
| `--mem-fastp-mb INT` | Snakemake memory request for fastp, in MB. | Default: 4000 |
| `--mem-reference-prepare-mb INT` | Memory request for reference preparation, in MB. | Default: 6000 |
| `--mem-bwa-index-mb INT` | Memory request for BWA indexing, in MB. | Default: 8000 |
| `--mem-star-index-mb INT` | Memory request for STAR indexing, in MB. | Default: 64000 |
| `--mem-bwa-map-mb INT` | Memory request for BWA mapping, in MB. | Default: 8000 |
| `--mem-star-map-mb INT` | Memory request for STAR mapping, in MB. | Default: 16000 |
| `--mem-picard-mb INT` | Memory request for Picard tasks, in MB. | Default: 81200 |
| `--mem-gatk-split-mb INT` | Memory request for GATK split tasks, in MB. | Default: 65000 |
| `--mem-sambamba-sort-mb INT` | Memory request for Sambamba sorting, in MB. | Default: 8000 |

#### denovo_detect_anno

Annotates mapped variants, applies DNA/RNA coverage and FDR filters, and exports candidate editing sites.

```
denovo_detect_anno --work-dir DIR --samples FILE --cores INT [--snpeff-dir DIR] [options]
```

| Parameter | Description | Default / requirement |
| --- | --- | --- |
| `--work-dir DIR` | Mapping work directory generated by denovo_detect_map. | Required |
| `--samples FILE` | Sample table used in the mapping step. | Required |
| `--cores INT` | Total Snakemake CPU limit. | Required |
| `--snpeff-dir DIR` | Root directory containing SnpEff database/ and config/. | Required when annotation is needed |
| `--species STRING` | Species to analyze; may be repeated or comma-separated. | Default: all in sample table |
| `--dna-min-coverage INT` | Minimum DNA coverage. | Default: 10 |
| `--dna-fdr FLOAT` | DNA FDR threshold. | Default: 0.05 |
| `--rna-min-coverage INT` | Minimum RNA coverage. | Default: 5 |
| `--rna-fdr FLOAT` | RNA FDR threshold. | Default: 0.05 |
| `--min-support INT` | Minimum independent RNA sample libraries supporting a site. | Default: 2 |
| `--total-error-rate FLOAT` | Total sequencing error-rate parameter. | Default: 0.005 |
| `--filter-only` | Reuse existing candidate tables and run filtering/export only. | Flag |
| `--reannotate` | Force SnpEff annotation and candidate extraction before filtering. | Flag |
| `--genic-mode STRING` | Genic candidate-extraction mode. | Default: c_numeric |
| `--accept-simple-snv` | Allow simple SNVs. | Flag; default enabled |
| `--no-accept-simple-snv` | Disable simple-SNV acceptance. | Flag |
| `--min-base-quality INT` | Minimum base quality used by mpileup. | Default: 30 |
| `--mpileup-options STRING` | Additional mpileup options. | Default: -u -v -t ADF,ADR |
| `--mpileup-memory-mb INT` | Snakemake memory request for mpileup, in MB. | Default: 12000 |
| `--snpeff-options STRING` | Options passed to SnpEff. | Default: -canon -ud 0 -v |

| Parameter | Description | Default / requirement |
| --- | --- | --- |
| | | -nodownload -noLog |
| **--snpeff-heap STRING** | Java heap size for SnpEff. | Default: 8g |
| **--snpeff-memory-mb INT** | Snakemake memory request for SnpEff, in MB. | Default: 12000 |
| **--snpeff-jar FILE** | Override the SnpEff JAR path inside the container. | Optional |
| **--snpeff-java FILE** | Override the Java launcher path inside the container. | Optional |

**Note.** --filter-only and --reannotate are alternative modes. --snpeff-dir is not needed for --filter-only or when all required annotated VCFs already exist.

### 3. Base-level count extraction

#### base_extract

Extracts A/C/G/T read counts at user-supplied known genomic sites from RNA-seq samples.

```
base_extract --sample-table FILE --out-dir DIR --gtf-dir DIR --site-dir DIR [options]
```

| Parameter | Description | Default / requirement |
| --- | --- | --- |
| **--sample-table FILE** | Sample table with sample_id, species, fq1, fq2 and genome_fasta. | Required |
| **--out-dir DIR** | Output/work directory. | Required |
| **--gtf-dir DIR** | Directory containing <species>.gtf files. | Required |
| **--site-dir DIR** | Directory containing <species>_known_sites.tsv files. | Required |
| **--threads INT** | Total Snakemake CPU budget. | Default: 30 |
| **--max-memory-mb INT** | Total Snakemake memory budget, in MB. | Default: 90000 |
| **--reference-prepare-threads INT** | Threads for reference preparation. | Default: 2 |
| **--fastp-threads INT** | Threads for fastp. | Default: 10 |
| **--star-index-threads INT** | Threads for STAR genome indexing. | Default: 15 |
| **--star-threads INT** | Threads for STAR mapping. | Default: 15 |
| **--samtools-threads INT** | Threads for samtools operations. | Default: 10 |
| **--picard-index-threads INT** | Threads for fallback BAM indexing. | Default: 2 |
| **--reditools-threads INT** | Threads per REDItoolKnown sample job. | Default: 2 |
| **--reference-prepare-memory-mb INT** | Memory for reference preparation, in MB. | Default: 6000 |
| **--fastp-memory-mb INT** | Memory for fastp, in MB. | Default: 4000 |
| **--star-index-memory-mb INT** | Memory for STAR indexing, in MB. | Default: 64000 |
| **--star-map-memory-mb INT** | Memory for STAR mapping, in MB. | Default: 16000 |
| **--q10-memory-mb INT** | Memory for Q10 filtering, in MB. | Default: 8000 |
| **--picard-memory-mb INT** | Memory for Picard, in MB. | Default: 81200 |
| **--reditools-memory-mb INT** | Memory for REDItoolKnown, in MB. | Default: 12000 |
| **--fastp-n-base-limit INT** | Maximum N-base count for fastp. | Default: 5 |
| **--fastp-qualified-quality INT** | Phred quality threshold for qualified bases. | Default: 15 |
| **--fastp-unqualified-percent INT** | Maximum percentage of unqualified bases. | Default: 50 |
| **--fastp-length-required INT\|none** | Minimum read length passed to fastp. | Default: 150 |
| **--fastp-enable-trim-poly-g** | Enable poly-G trimming. | Flag |
| **--fastp-disable-trim-poly-g** | Disable poly-G trimming. | Flag; default |
| **--star-sjdb-overhang INT** | STAR splice-junction database overhang. | Default: 149 |
| **--star-limit-genome-generate-ram INT** | STAR genome-generation RAM limit, in bytes. | Default: 60000000000 |
| **--star-limit-bam-sort-ram INT** | STAR BAM-sorting RAM limit, in bytes. | Default: 12884901888 |
| **--star-genome-sa-index-nbases INT\|auto** | STAR genome SA-index nBases setting. | Default: auto |
| **--star-multimap-max INT** | Maximum number of mapping loci per read. | Default: 1 |
| **--star-mismatch-max INT** | STAR maximum mismatch setting. | Default: 10 |
| **--star-twopass-mode STRING** | STAR two-pass mapping mode. | Default: Basic |
| **--star-out-reads-unmapped STRING** | STAR output setting for unmapped reads. | Default: Fastx; Fastx\|none |
| **--q10-mapq INT** | Minimum mapping quality for Q10 filtering. | Default: 10 |
| **--reditools-min-coverage INT** | Minimum coverage for REDItoolKnown. | Default: 1 |
| **--reditools-min-base-quality INT** | Minimum base quality for REDItoolKnown. | Default: 25 |
| **--reditools-min-mapq INT** | Minimum mapping quality for REDItoolKnown. | Default: 10 |
| **--reditools-min-variant-reads INT** | Minimum variant-read count. | Default: 0 |
| **--reditools-min-editing-frequency FLOAT** | Minimum editing frequency. | Default: 0.0 |
| **--picard-keep-duplicates** | Retain duplicate reads. | Flag |

| Parameter | Description | Default / requirement |
| --- | --- | --- |
| `--picard-remove-duplicates` | Remove duplicate reads. | Flag; default |
| `--picard-no-create-index` | Use samtools rather than Picard to create the BAM index. | Flag |
| `--picard-create-index` | Let Picard create the BAM index. | Flag; default |
| `--picard-do-not-assume-sorted` | Disable Picard ASSUME_SORTED. | Flag |
| `--picard-assume-sorted` | Enable Picard ASSUME_SORTED. | Flag; default |
| `--picard-validation-stringency STRING` | Picard validation stringency. | Default: SILENT |
| `--resume` | Reuse valid completed workflow outputs and rerun incomplete or changed steps. | Flag |
| `--force_reditool / --force-reditool` | Validate/reuse compatible in-workdir Picard BAMs and force REDItoolKnown and downstream steps. | Flag |

### 4. Differential editing analysis

#### pairwise_tests

Tests RNA-editing differences between user-defined sample groups.

```
pairwise_tests --input FILE --group NAME=SAMPLES [--group NAME=SAMPLES ...] --comparisons A:B[,C:D,...] --outdir DIR [options]
```

| Parameter | Description | Default / requirement |
| --- | --- | --- |
| `--input FILE` | Input sample-level A/G editing-count matrix. | Required |
| `--group NAME=SAMPLES` | Defines a group and its comma-separated sample IDs; may be repeated. | Required; at least 2 groups |
| `--comparisons A:B[,C:D,...]` | Pairwise comparisons between defined groups. | Required |
| `--outdir DIR` | Output directory. | Required |
| `--min_coverage INT` | Minimum A+G read coverage for a valid sample/site. | Default: 3 |
| `--fdr_cutoff FLOAT` | BH-FDR significance threshold. | Default: 0.05 |
| `--force` | Replace existing directories for the requested comparisons. | Flag |

**Note.** The analysis reports Student's t-test, Fisher's exact test, REDIT-LLR and REDIT-Regression results.

### 5. Cross-species orthology analysis

#### ortho_edit

Identifies orthologous editing sites using longest-CDS sequences and CDS candidate-site files.

```
ortho_edit --cds_dir DIR --edit_txt_dir DIR --work_dir DIR [--threads INT]
```

| Parameter | Description | Default / requirement |
| --- | --- | --- |
| `--cds_dir DIR` | Directory containing *_longestcds.fasta files. | Required |
| `--edit_txt_dir DIR` | Directory containing *_candi_cds_sites.txt files. | Required |
| `--work_dir DIR` | Output and working directory. | Required |
| `--threads INT` | CPU thread budget for parallel workflow steps. | Default: 8 |

**Note.** The workflow rebuilds its generated result directories under --work_dir on each run.

### 6. Conserved editing-site analysis

#### conserve_plot

Filters and visualizes conserved orthologous editing sites across species.

```
conserve_plot --annotated FILE --cds_dir DIR --min_species INT --species_order STRING --outdir DIR [options]
```

| Parameter | Description | Default / requirement |
| --- | --- | --- |
| `--annotated FILE` | Annotated homologous editing-site table from ortho_edit. | Required |
| `--cds_dir DIR` | Directory containing *_longestcds.fasta files. | Required |
| `--min_species INT` | Minimum number of species in which a site must be detected. | Required |
| `--species_order STRING` | Comma-separated species order for plots and exports. | Required |
| `--outdir DIR` | Output directory. | Required |
| `--source_priority STRING` | Comma-separated priority used to select representative transcripts. | Optional |
| `--gtf SPECIES=FILE` | Species-specific GTF for genomic-coordinate conversion; may be repeated. | Optional |

| Parameter | Description | Default / requirement |
| --- | --- | --- |
| **`--col INT`** | Number of columns in the plot layout. | Default: 8 |

**Note.** --species_order controls display order, whereas --source_priority controls representative-transcript selection.

### 7. RNA-only homologous-site recovery、integration and visualization

#### find_back

Recovers homologous editing sites from RNA-only samples and classifies supported sites as known or novel.

```
find_back --sample_table FILE --out_dir DIR --cds_pos_dir DIR --edit_txt_dir DIR --candi_dir DIR [options]
```

| Parameter | Description | Default / requirement |
| --- | --- | --- |
| **`--sample_table FILE`** | Sample manifest with sample_id, individual, species, type, fq1, fq2 and ref. | Required |
| **`--out_dir DIR`** | Output directory. | Required |
| **`--cds_pos_dir DIR`** | Species-specific CDS-position files from ortho_edit. | Required |
| **`--edit_txt_dir DIR`** | Original known-site references for Known/Novel classification. | Required |
| **`--candi_dir DIR`** | Candidate-site annotations generated by ortho_edit. | Required |
| **`--gtf species=FILE`** | GTF for a species requiring CDS-to-genome coordinate conversion; may be repeated. | Optional |
| **`--min_samples INT`** | Minimum number of supporting samples for site classification. | Default: 1 |
| **`--mapping_jobs INT`** | Maximum number of concurrent sample-level mapping workflows. | Default: 2 |
| **`--fastp_threads INT`** | Threads per fastp process. | Default: 2 |
| **`--bwa_threads INT`** | Threads per BWA process. | Default: 5 |
| **`--sort_threads INT`** | Threads per Sambamba sort process. | Default: 5 |
| **`--sort_mem STRING`** | Memory per Sambamba sort process. | Default: 12G |
| **`--threads INT`** | Total CPU-thread budget for REDItoolKnown; each sample job uses 2 threads. | Default: 20; even integer ≥2 |
| **`--min_length INT`** | Minimum read length passed to fastp. | Default: 150 |
| **`--resume`** | Reuse completed Mapping/Picard and REDItoolKnown results when valid. | Flag |
| **`--force_reditool`** | Validate/reuse compatible Picard BAMs and force REDItoolKnown and downstream recovery. | Flag |

**Note.** A supplied GTF is used only for genomic-coordinate conversion. Without it, CDS-level recovery and Known/Novel classification are still performed.

#### add_new_site

Integrates newly recovered supported sites into the annotated homologous-site table.

```
add_new_site --annotated FILE --sites FILE [--sites FILE ...] --outdir DIR
```

| Parameter | Description | Default / requirement |
| --- | --- | --- |
| **`--annotated FILE`** | Original annotated homologous editing-site CSV. | Required |
| **`--sites FILE`** | Supported-site TSV to integrate; may be supplied multiple times. | Required; at least 1 |
| **`--outdir DIR`** | Output directory for the updated annotation table and log. | Required |

**Note.** Site matching uses transcript:cds_pos identifiers.

#### find_back_plot

Runs supplementary conserved-site filtering and plotting using the updated annotation table.

```
find_back_plot --annotated FILE --cds_dir DIR --outdir DIR --group_col STRING --min_species INT --species_order STRING
[options]
```

| Parameter | Description | Default / requirement |
| --- | --- | --- |
| **`--annotated FILE`** | Updated annotated table, normally generated by add_new_site. | Required |
| **`--cds_dir DIR`** | Directory containing *_longestcds.fasta files. | Required |
| **`--outdir DIR`** | Output directory. | Required |
| **`--group_col STRING`** | Site-group column used for the analysis. | Required; ID2_group or new_id2_group |
| **`--min_species INT`** | Minimum number of edited species. | Required |
| **`--species_order STRING`** | Comma-separated species order. | Required |
| **`--source_priority STRING`** | Species priority for representative-transcript selection. | Optional |
| **`--col INT`** | Number of columns in the plot layout. | Default: 8 |

### 8. Additional utilities

#### add_cds_sites_genomic_coordinates

Maps species-specific CDS positions in an annotated table to genomic coordinates.

```
add_cds_sites_genomic_coordinates --input FILE --gtf SPECIES=FILE [--gtf SPECIES=FILE ...] --output FILE
```

| Parameter | Description | Default / requirement |
| --- | --- | --- |
| **`--input FILE`** | Input annotated CSV. | Required |
| **`--gtf SPECIES=FILE`** | GTF path associated with a species; may be repeated. | Required |
| **`--output FILE`** | Output TSV with genomic-coordinate annotations. | Required |

#### extract_cds_candidate_sites

Extracts synonymous and missense CDS sites for orthology analysis.

```
extract_cds_candidate_sites --input FILE --output FILE
```

| Parameter | Description | Default / requirement |
| --- | --- | --- |
| **`--input FILE`** | Input annotated editing-site TSV. | Required |
| **`--output FILE`** | Output six-column CDS candidate-site TXT. | Required |

#### extract_longest_cds

Extracts the longest CDS transcript for each gene.

```
extract_longest_cds --gtf FILE --genome FILE --output FILE
```

| Parameter | Description | Default / requirement |
| --- | --- | --- |
| **`--gtf FILE`** | Input GTF annotation. | Required |
| **`--genome FILE`** | Reference genome FASTA. | Required |
| **`--output FILE`** | Output longest-CDS FASTA. | Required |

#### genome_site_cds_position

Maps genomic candidate sites to CDS coordinates using the genome annotation.

```
genome_site_cds_position --species STRING --sites FILE --gtf FILE --genome FILE --outdir DIR
```

| Parameter | Description | Default / requirement |
| --- | --- | --- |
| **`--species STRING`** | Species prefix used in output filenames. | Required |
| **`--sites FILE`** | TSV containing chromosome, 1-based genomic position and optional strand. | Required |
| **`--gtf FILE`** | Genome annotation GTF. | Required |
| **`--genome FILE`** | Uncompressed reference genome FASTA. | Required |
| **`--outdir DIR`** | Output directory. | Required |

#### prepare_snpeff_gtf

Prepares a representative species-specific GTF and genome link for SnpEff.

```
prepare_snpeff_gtf --reference_dir DIR --output_dir DIR --species STRING [--force]
```

| Parameter | Description | Default / requirement |
| --- | --- | --- |
| **`--reference_dir DIR`** | Directory containing <species>.fa and <species>.gtf. | Required |
| **`--output_dir DIR`** | SnpEff reference output directory. | Required |
| **`--species STRING`** | Species identifier. | Required |
| **`--force`** | Regenerate an existing representative GTF and genome link. | Flag |

**Note.** Coding genes retain the transcript with the longest total CDS length. For noncoding genes, the transcript with the longest total spliced exon length is retained; if exon features are unavailable, transcript feature span is used as a fallback.

#### supported_sites_to_editing_counts

Converts a supported_sites_ge1 table into a sample-level A/G read-count matrix.

```
supported_sites_to_editing_counts --input FILE --species STRING --work_dir DIR
```

| Parameter | Description | Default / requirement |
| --- | --- | --- |
| **`--input FILE`** | Input supported_sites_ge1 TSV. | Required |
| **`--species STRING`** | Species name used in the output filename. | Required |
| **`--work_dir DIR`** | Output working directory. | Required |

**Note.** The output filename is <species>_editing_counts.tsv.
